# Shuttle Factor-Mediated Direct Proteasomal Targeting for a Ubiquitin-Independent Degrader Platform

**DOI:** 10.64898/2026.12.24.776598

**Authors:** Seh Hoon Park, Keyng Min Kim, Soo-Yeon Lee, Eunseo Kim, Yejin Jang, Dohyun Han, Jae-Hwan Nam, Min Jae Lee

## Abstract

Proteasome shuttle factors mediate the delivery of ubiquitinated substrates to the 26S proteasome while remaining resistant to degradation. Based on this shuttling mechanism, we developed a ubiquitin-independent proteasomal targeting (UiPT) degrader that comprises a proteasome-engaging Ub-like domain and an interchangeable target-binding intrabody. UiPT induced rapid, proteasome-dependent degradation without requiring substrate ubiquitination. Exchange of the antibody module enabled degradation of diverse proteins, including c-Fos, KRAS, c-Myc, YAP, and tau, as well as selective degradation of phosphorylated IκB and mutant KRAS(G12C), demonstrating both platform versatility and chemical modification specificity. Quantitative proteomic analyses also revealed highly specific substrate degradation with minimal proteome-wide perturbation. UiPT depleted KRAS oncoproteins *in vivo*, suppressed downstream signaling and tumor growth, and was compatible with viral and non-viral delivery. Collectively, these findings establish UiPT as a modular, stable, ubiquitin-independent protein degrader platform that harnesses the substrate-shuttling principle of the proteasome.

**Teaser:** UiPT is a shuttle factor-mimetic degrader that drives Ub-independent and selective substrate degradation.

## Introduction

Protein homeostasis in eukaryotic cells depends on the coordinated regulation of protein synthesis, folding, and degradation (*1, 2*). Selective protein degradation is essential for this balance, removing damaged or misfolded proteins while dynamically controlling the abundance of functional proteins (*3, 4*). The ubiquitin (Ub)-proteasome system (UPS) is a principal pathway for selective intracellular protein turnover (*5*). In the canonical UPS, Ub is activated by an E1 enzyme, transferred to an E2 conjugating enzyme, and ultimately conjugated to selected substrates through the action of E3 Ub ligases, which confer much of the substrate specificity of the pathway (*6*). Ubiquitinated substrates are subsequently recognized by the 26S proteasome, a multisubunit ATP-dependent protease comprising a 20S core particle capped by one or two 19S regulatory particles (*7*). Following recognition, substrates are deubiquitinated, unfolded by the AAA+ ATPases of the 19S, and translocated into the 20S for proteolysis (*8, 9*).

The selective proteolytic capacity of the UPS has provided the biological foundation for therapeutic protein degradation. Targeted protein degradation (TPD) has emerged as a promising strategy for eliminating disease-associated proteins that are difficult to modulate through conventional occupancy-based pharmacology (*10, 11*). Unlike conventional inhibitors, degraders operate through an event-driven mechanism, enabling repeated rounds of target turnover (*12, 13*). Proteolysis-targeting chimeras (PROTACs) and molecular glue degraders exemplify this principle by inducing or stabilizing proximity between a protein of interest and an E3 ligase, thereby promoting substrate ubiquitination and subsequent degradation by the 26S proteasome (*14, 15*). Despite their growing success, the repertoire of E3 ligases amenable to degrader development remains highly restricted, with CRBN and VHL accounting for the majority of established PROTAC systems (*16, 17*). This dependency can also confer resistance, as loss, downregulation, or mutation of components within the recruited E3 ligase machinery has been shown to impair PROTAC activity (*18–20*). Moreover, productive degradation requires appropriate E3-substrate geometry and accessible substrate lysine residues to support efficient ubiquitination (*21–23*).

Direct recruitment to the proteasome provides an alternative route to protein degradation that does not require substrate ubiquitination (*24*). Early studies demonstrated that proteasome tethering alone can be sufficient to trigger Ub-independent substrate degradation (*25–27*). Similar mechanisms also occur naturally, where proteasome-directed substrate delivery can bypass canonical Ub-dependent recognition (*28–31*). Direct-to-proteasome TPD has subsequently diversified through a range of proteasome-engagement strategies, including small-molecule approaches as well as peptide- or protein-based modalities targeting the 20S or the 19S subcomplexes (*32–41*). Proteasome-directed degradation has also been achieved through engineered degrons and Ub-based recognition signals that direct substrates toward proteasomal destruction (*42–46*). Beyond direct engagement of proteasomal subunits, USP14-directed chimeras have expanded this concept by using IU1-derived ligands to recruit targets to the 26S proteasome (*47, 48*). Furthermore, the midnolin–proteasome pathway has been redirected toward selected targets through midnolin-based chimeras (*49, 50*). Together, these studies establish proteasomal substrate delivery as a viable foundation for TPD, yet classical proteasome shuttle factors have rarely been exploited for targeted protein degradation.

Among endogenous pathways for proteasomal substrate delivery, shuttle factors, including RAD23A/B and ubiquilins, mediate the delivery of substrates to the 26S proteasome (*51–53*). Their architecture typically couples a Ub-like (UBL) domain that engages the proteasome to one or more Ub-associated (UBA) domains that bind Ub chains (*54*). Rather than serving as stable proteasome components, these factors dock transiently at 19S Ub receptors, including PSMD2/Rpn1, PSMD4/Rpn10, and ADRM1/Rpn13, with individual UBL domains exhibiting distinct receptor preferences (*55–57*). Importantly, they can engage the proteasome without undergoing concomitant degradation, allowing substrate delivery to be uncoupled from destruction of the shuttle factor itself (*58*). Mechanistic studies of RAD23 have attributed this stability, at least in part, to the absence of an efficient proteasomal initiation region and to protective effects of its C-terminal UBA domain, which suppresses degradation (*59, 60*). The ability of proteasome shuttle factors to deliver substrates while remaining stable during proteasomal engagement led us to explore whether this mechanism could be adapted for targeted protein degradation.

Here, we repurposed the substrate-delivery principle of proteasome shuttle factors to develop UiPT, a genetically encoded, protein-based TPD strategy. By replacing the Ub-binding function of a shuttle factor with a target-specific binding module while retaining its proteasome-interacting UBL domain, we generated heterobifunctional degraders that redirect selected proteins to the 26S proteasome. UiPT induced proteasome-dependent, Ub-independent degradation while remaining stable during target turnover, and both properties were recapitulated in a purified system. Furthermore, the modularity, proteome-wide selectivity, and *in vivo* anti-tumor activity of UiPT support its potential as a versatile therapeutic TPD platform.

## Results

### Development of UiPT as a stable, shuttle factor-like degrader

Proteasome shuttle factors deliver ubiquitinated substrates to the 26S proteasome while remaining relatively stable during substrate turnover. We hypothesized that replacing their UBA-mediated recognition of ubiquitinated substrates with a target-specific binder would redirect substrate delivery to selected proteins while retaining the stability of the shuttle-factor scaffold. Accordingly, we designed UiPT, a chimera comprising a proteasome-interacting UBL module linked to an interchangeable target-binding module, with the potential to support repeated rounds of substrate delivery (Fig. 1A).

**Fig. 1.**
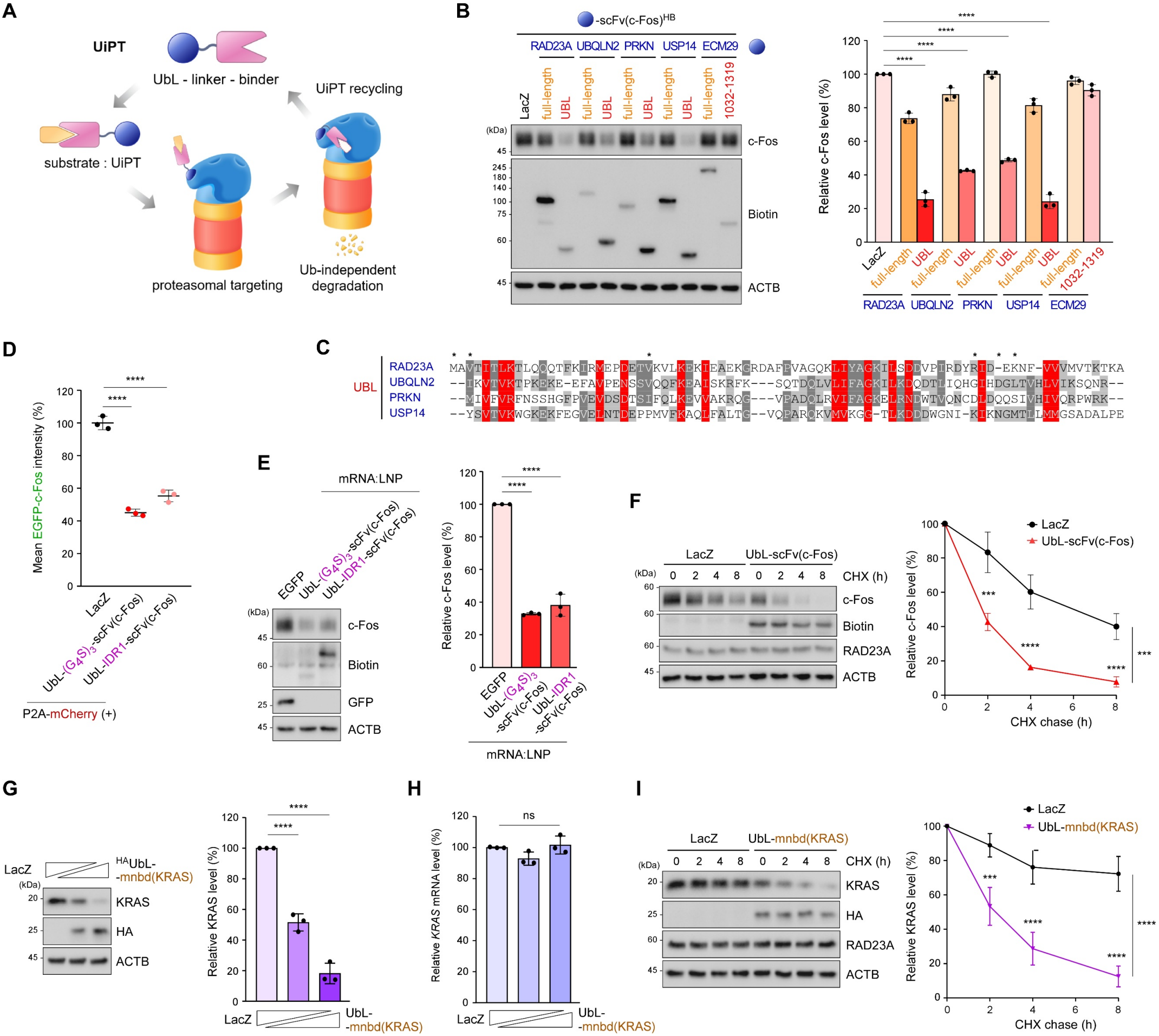
Shuttle factor-like UiPT induces targeted protein degradation. (**A**) Schematic of UiPT-mediated substrate delivery, proteasomal degradation, and recycling. Unless otherwise indicated, chimeras contain a (G_4_S)_3_ linker. (**B**) A549 cells co-expressing c-Fos and the indicated full-length (FL) proteins or their ubiquitin-like (UBL) domains fused to scFv(c-Fos) were analyzed by immunoblotting (IB) after 24 h. Left, representative IBs; right, c-Fos quantification relative to β-actin. *N* = 3, mean ± SD, \*\*\*\**P* < 0.0001; one-way ANOVA with Tukey’s post hoc test. (**C**) Multiple sequence alignment of RAD23A, UBQLN2, PRKN, and USP14 UBL domains. (**D**) HEK293T cells stably expressing EGFP-c-Fos were transfected with RAD23A UBL (UbL)-based UiPT constructs containing or lacking RAD23A intrinsically disordered region 1 (IDR1), followed by P2A-mCherry. EGFP fluorescence in mCherry-positive cells was measured by flow cytometry at 24 h. *N* = 3, mean ± SD, \*\*\*\**P* < 0.0001; one-way ANOVA with Tukey’s post hoc test. (**E**) A549 cells co-transfected with a c-Fos plasmid and mRNAs encoding EGFP or indicated UiPT constructs were analyzed by IB. (**F**) Cycloheximide (CHX) chase assay of c-Fos co-expressed with UiPT in A549 cells. (**G**) HEK293T cells were co-transfected with a fixed amount of KRAS plasmid and increasing amounts of UbL fused to a KRAS-targeting monobody; total plasmid DNA was kept constant. KRAS was quantified by IB. (**H**) KRAS mRNA from (G) was measured by qRT-PCR relative to GAPDH. (**I**) CHX chase assay of KRAS co-expressed with degrader in HEK293T cells. In (**E**), (**F**), (**G**), and (**I**), protein levels were normalized to β-actin; protein levels of CHX chase assay were additionally normalized to 0 h within each group. *N* = 3, mean ± SD for (D) to (I); \*\*\**P* < 0.001, \*\*\*\**P* < 0.0001, ns, not significant; one-way ANOVA with Tukey’s post hoc test (D, E, G, H) or two-way ANOVA with Sidak’s post hoc test (F, I). *See* Supplementary Figure 1.

We initially focused on RAD23A, a well-characterized proteasome shuttle factor whose N-terminal UBL domain mediates proteasome binding, whereas its UBA domains recognize ubiquitinated substrates (*61*). To optimize UiPT architecture, we generated a series of RAD23A-derived chimeras containing progressive C-terminal truncations fused to scFv(c-Fos). The isolated UBL domain produced the greatest reduction in c-Fos protein levels, while a construct retaining the first intrinsically disordered region (IDR1) also exhibited substantial degradation activity (fig. S1A). Neither construct altered c-Fos mRNA levels, and replacement of the UBL domain with other RAD23A regions abolished degradation activity (fig. S1, B and C).

Although engineering endogenous shuttle factors provided a logical starting point, we reasoned that other proteasome-interacting proteins might also serve as effective scaffolds for efficient target degradation. To explore this possibility, we fused scFv(c-Fos) to full-length RAD23A, UBQLN2, PRKN, USP14, and ECM29, and evaluated these constructs alongside corresponding chimeras containing only their proteasome-interacting domains in parallel. Notably, all four UBL-based chimeras reduced c-Fos abundance, whereas their full-length counterparts and the ECM29-derived construct were substantially less effective (Fig. 1B). Among the active modules, RAD23A and USP14 UBL domains showed the greatest activity. Given the reported micromolar interaction between the RAD23A UBL with PSMD4 and the comparatively strong nanomolar association of USP14 UBL with the 26S proteasome, we selected the RAD23A UBL (UbL) as the principal proteasome interacting module, to minimize potential interference with endogenous proteasome interactions (*54, 62*). Sequence alignment revealed conserved features among the active UBL domains, including residues corresponding to the proteasome-interacting surface of RAD23A (Fig. 1C). These results suggest that distinct UBL domains may share structural determinants that enable target degradation.

We next validated UbL-based UiPT using flow cytometry. Expression of either UbL-(G_4_S)_3_-scFv(c-Fos) or UbL-IDR1-scFv(c-Fos) reduced EGFP-c-Fos fluorescence (Fig. 1D). Both constructs also reduced c-Fos protein levels following mRNA transfection without affecting c-Fos mRNA abundance (Fig. 1E and fig. S1E). Cycloheximide (CHX) chase experiments confirmed accelerated c-Fos turnover, whereas degrader remained stable, exhibiting a degradation profile comparable to endogenous RAD23A (Fig. 1F and fig. S1D).

To determine whether UiPT-mediated degradation extends beyond antibody-based binders and c-Fos, we next targeted KRAS using the previously reported monobody NS1 (*63*). Increasing expression of UbL-mnbd(KRAS) progressively reduced overexpressed KRAS protein abundance without altering KRAS mRNA levels (Fig. 1, G and H). CHX chase analysis further demonstrated accelerated KRAS turnover, whereas the anti-KRAS UiPT remained stable (Fig. 1I and fig. S1F). Together, these findings establish UiPT as a shuttle factor-like degrader that promotes target-specific protein turnover while preserving its stability.

### UiPT-mediated degradation suppresses oncogenic signaling and cancer cell proliferation

We next investigated the functional consequences of UiPT-mediated degradation in cancer cells. In H358 lung adenocarcinoma cells harboring endogenous mutant KRAS (G12C), expression of the previously characterized RAS inhibitor NS1 (mnbd(KRAS)) reduced ERK1/2 phosphorylation without affecting KRAS protein abundance (Fig. 2A) (*63*). Notably, UbL-mnbd(KRAS) induced substantial KRAS depletion and further suppressed ERK1/2 phosphorylation compared with mnbd(KRAS) alone, while total ERK1/2 levels remained unchanged (Fig. 2A). KRAS mRNA abundance was unaffected, confirming that the reduction in KRAS occurred through post-translational mechanisms (Fig. 2B). Functionally, mnbd(KRAS) expression attenuated cell proliferation and colony formation, whereas UbL- mnbd(KRAS) produced significantly greater suppression in both assays (Fig. 2, C and D). Annexin V/7-AAD staining further revealed an increased apoptotic population following UiPT expression (Fig. 2E and fig. S2A). Collectively, these findings demonstrate that coupling the inhibitory binder mnbd(KRAS) to the proteasome-recruiting UbL domain enhances the suppression of KRAS-dependent signaling and cancer cell growth through targeted protein degradation.

**Fig. 2.**
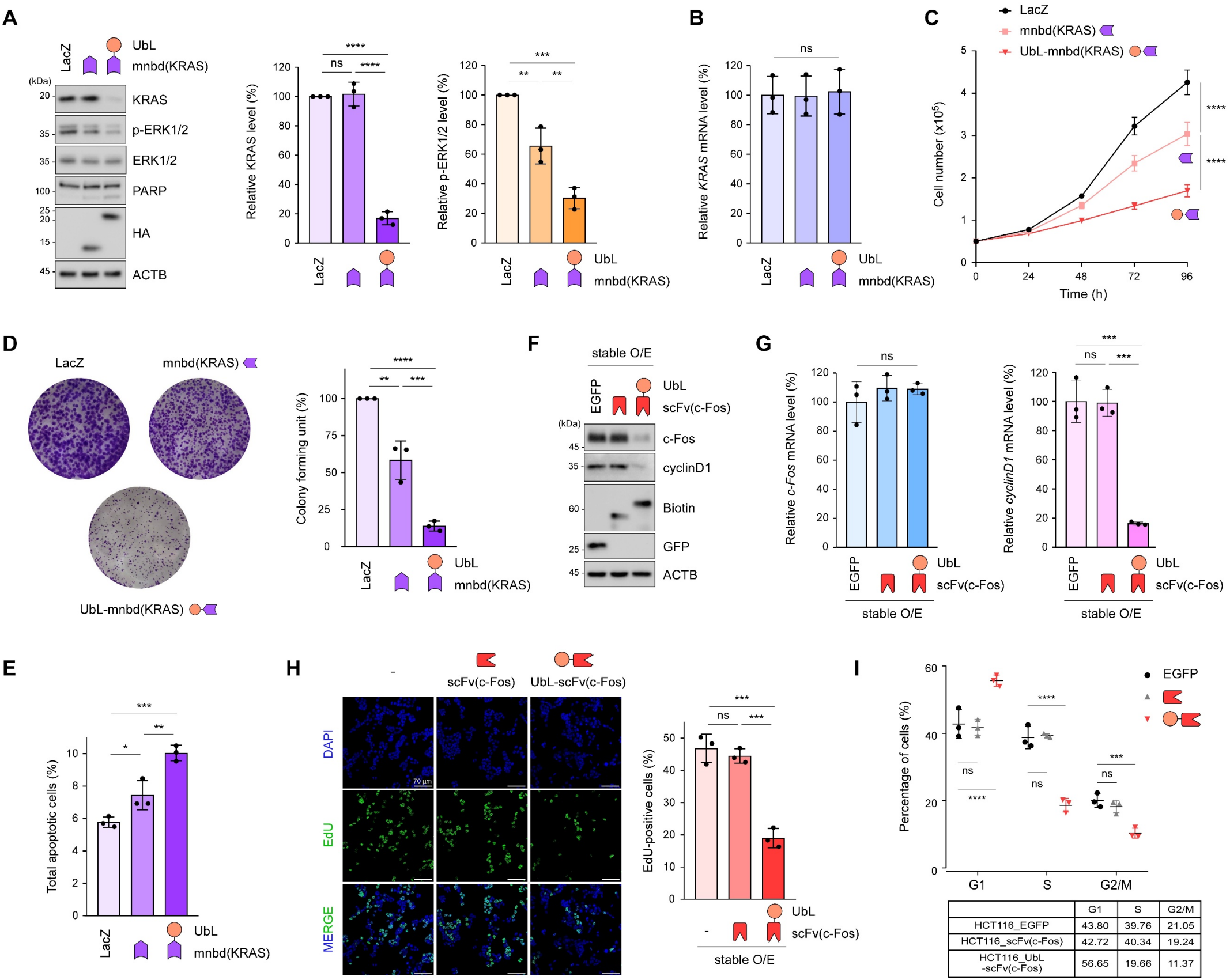
UiPT-mediated degradation suppresses oncogenic signaling and cancer cell proliferation. (**A**) H358 cells were transfected with the indicated constructs for 24 h and analyzed by immunoblotting (IB). KRAS and phospho-ERK1/2 levels were quantified relative to β-actin. (**B**) KRAS mRNA was measured by quantitative RT-PCR (qRT-PCR) and normalized to GAPDH. (**C**) Proliferation of transfected H358 cells was assessed by cell counting at 0, 24, 48, 72, and 96 h. (**D**) Colony formation by transfected H358 cells was assessed by crystal violet staining; right, colony quantification normalized to control. (**E**) Apoptotic H358 cells were quantified by annexin V-based analysis. (**F**) Endogenous proteins were analyzed by IB in HCT116 cells stably expressing EGFP, scFv(c-Fos), or c-Fos targeting UiPT. (**G**) c-Fos and cyclin D1 mRNA levels in the stable cells from (F) were quantified by qRT-PCR relative to GAPDH. (**H**) DNA synthesis in the indicated HCT116 cells was assessed by 5-ethynyl-2′-deoxyuridine (EdU) incorporation and DAPI staining. Representative fluorescence images and percentages of EdU-positive cells are shown. Scale bars, 70 μm. (**I**) Cell-cycle distribution of HCT116 stable cells was determined by flow cytometry; percentages in G1, S, and G2/M phases are shown. Data are mean ± SD (*N* = 3), for (A), (D), (E), (G), and (H), one-way ANOVA with Tukey’s post hoc test; for (C) and (I), two-way ANOVA with Sidak’s post hoc test. ns, not significant; \**P* < 0.05, \*\**P* < 0.01, \*\*\**P* < 0.001, \*\*\*\**P* < 0.0001. *See* Supplementary Figure 2.

We also examined the functional consequences of c-Fos degradation in HCT116 colorectal cancer cells stably expressing UbL-scFv(c-Fos). Unlike mnbd(KRAS), the c-Fos-binding scFv alone had no appreciable effect on c-Fos abundance or downstream signaling, whereas UbL-scFv(c-Fos) markedly reduced endogenous c-Fos and cyclin D1 protein levels (Fig. 2F). While c-Fos mRNA abundance remained unchanged, cyclin D1 mRNA was substantially decreased, consistent with impaired c-Fos-dependent transcriptional activity (Fig. 2G). Anti-c-Fos UiPT expression also significantly inhibited cell proliferation and colony formation, whereas scFv(c-Fos) alone had no detectable effect (fig. S2, B and C). Consistently, EdU incorporation was markedly reduced, accompanied by an increased G1-phase population and a corresponding decrease in S-phase cells (Fig. 2, H and I, and fig. S2D). Together, these results demonstrate that UiPT-mediated target degradation effectively suppresses oncogenic signaling and cell-cycle progression, yielding substantially greater functional effects than the target binding alone.

### Heterobifunctional UiPT promotes target recruitment to the 26S proteasome

To define the molecular requirements underlying UiPT-mediated degradation, we first examined whether its proteasome-binding and target-recognition modules must be physically linked. Co-expression of UbL and mnbd(KRAS) as separate proteins failed to reduce KRAS abundance, whereas their covalent fusion induced substantial degradation (Fig. 3A). Similar results were observed with the c-Fos-targeting UbL-scFv chimera (Fig. 3B) and a GFP-targeting UbL-VHH construct (fig. S3, A and B), establishing heterobifunctionality as a prerequisite for UiPT activity.

**Fig. 3.**
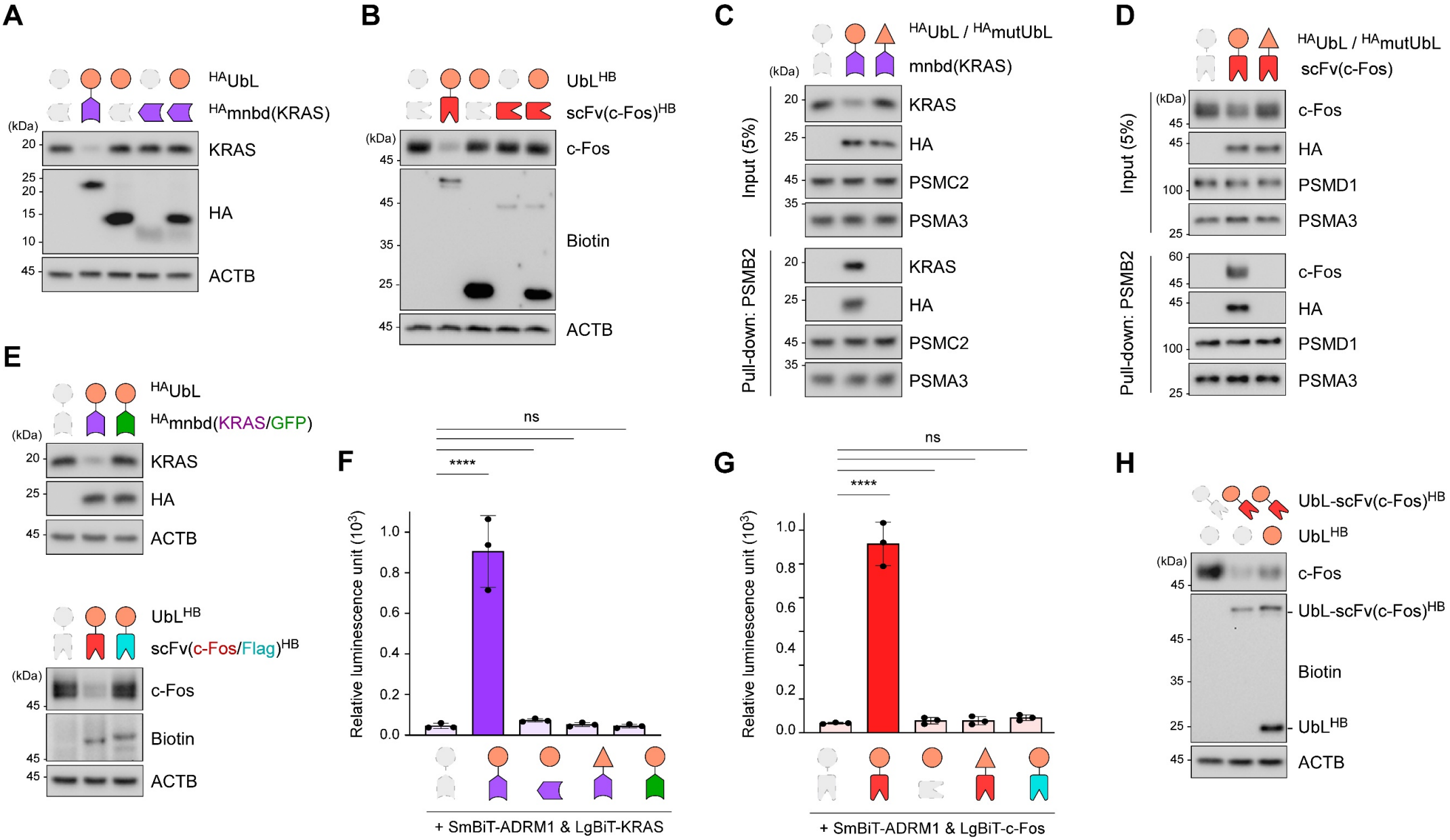
Mechanistic characterization of UiPT-mediated target recruitment and proteasomal degradation. (**A and B**) HEK293T (A) or A549 (B) cells were co-transfected with KRAS or c-Fos, respectively, and the indicated individual or fused UiPT modules for 24 h. Whole-cell lysates (WCLs) were analyzed by immunoblotting (IB). (**C and D**) HEK293 cells stably expressing biotin-tagged PSMB2 were transfected with KRAS-targeting (C) or c-Fos-targeting (D) UiPT constructs for 21 h, followed by MG132 treatment for 3 h. The mutant UbL (_mut_UbL) contains six alanine substitutions (K8A, L10A, I49A, F71A, V73A, and M75A; Fig. 1C). Affinity-purified proteasomes and input lysates were analyzed by IB for target proteins, chimeras, and proteasome subunits. (**E**) HEK293T cells co-expressing KRAS and the indicated KRAS-targeting or non-cognate UiPT constructs (top), or A549 cells co-expressing c-Fos and the indicated c-Fos-targeting or non-cognate constructs (bottom), were analyzed by IB after 24 h. (**F and G**) NanoBiT assays were performed using SmBiT-ADRM1 and LgBiT-KRAS (F) or LgBiT-c-Fos (G), together with the indicated degrader constructs or controls. Cells were co-transfected for 42 h and treated with MG132 for 6 h before luminescence measurement. *N* = 3, mean ± SD, \*\*\*\**P* < 0.0001, ns, not significant; one-way ANOVA with Tukey’s post hoc test. (**H**) A549 cells were co-transfected with c-Fos and UbL-scFv(c-Fos)^HB^ in the presence or absence of free UbL^HB^ for 24 h to assess its competitive effect on UiPT-mediated degradation. WCLs were analyzed by IB. *See* Supplementary Figure 3.

We next investigated whether productive target degradation requires proteasome engagement by the UbL domain. To disrupt the proteasome-binding interface, we introduced six alanine substitutions (K8A, L10A, I49A, F71A, V73A, and M75A) into UbL. Affinity purification of PSMB2-tagged 26S proteasomes revealed co-purification of KRAS or c-Fos with their respective wild-type UiPT constructs, whereas neither the mutant chimeras nor their targets were appreciably recovered (Fig. 3, C and D). Importantly, the mutant retained its ability to bind c-Fos but failed to interact with proteasome subunits, confirming selective disruption of proteasome recruitment (fig. S3C). Likewise, replacement of the cognate KRAS- or c-Fos-binding module with a non-cognate binder abolished target degradation (Fig. 3E), demonstrating the requirement for target-specific recognition. Consistently, neither the proteasome-binding-deficient mutant nor the non-cognate binder control induced GFP-ODC degradation, further supporting the requirement for both functional modules (fig. S3D).

To determine whether these interactions promote target–proteasome proximity in live cells, we employed NanoBiT complementation assays using SmBiT-tagged ADRM1 and LgBiT-tagged KRAS or c-Fos. Both UbL-mnbd(KRAS) and UbL-scFv(c-Fos) markedly increased luminescence, whereas separately expressed modules, proteasome-binding-deficient mutants, and non-cognate binder controls generated only background signals (Fig. 3, F and G). Finally, co-expression of free UbL attenuated UiPT-mediated c-Fos degradation, and a similar competitive effect was observed for GFP-ODC, further implicating UbL-mediated proteasome engagement as a critical determinant of degrader activity (Fig. 3H and fig. S3E). Collectively, these findings demonstrate that UiPT functions as a heterobifunctional degrader that recruits target proteins to the 26S proteasome through the coordinated action of its proteasome-binding and target-recognition modules, thereby enabling TPD.

### UiPT mediates Ub-independent proteolysis with shuttle factor-like stability

To delineate the underlying degradation pathway and assess its dependence on ubiquitination, we evaluated TPD activity following inhibition of proteasomal proteolysis, lysosomal degradation, or Ub activation. UbL-(G_4_S)_3_-scFv(c-Fos)-mediated EGFP-c-Fos degradation was blocked by the proteasome inhibitor MG132 but not by the lysosomal inhibitor bafilomycin A1 (BafA1), confirming its dependence on proteasomal rather than lysosomal proteolysis. Notably, inhibition of Ub activation by MLN7243 caused substantial accumulation of EGFP-c-Fos in control cells but failed to prevent its degradation by the UbL-scFv(c-Fos), indicating that the degrader bypasses the requirement for ubiquitination in substrate turnover (Fig. 4A). Anti-GFP UiPT also enhanced the proteasomal degradation of GFP-ODC, a naturally Ub-independent substrate, as evidenced by its sensitivity to MG132 but not to MLN7243 or BafA1. This observation further supports the ability of UiPT to promote substrate delivery to the proteasome independently of Ub-mediated recognition (Fig. 4B and fig. S4A). CHX chase experiments further showed that EGFP-c-Fos degradation remained accelerated under MLN7243 treatment, whereas MG132 prevented this effect (Fig. 4C and fig. S4B). To further investigate whether anti-c-Fos UiPT-mediated degradation requires direct substrate ubiquitination, we generated a lysine-less ^HA^c-Fos mutant (K0) in which all lysine residues were replaced with arginine. Both UiPT variants efficiently depleted ^HA^c-Fos (K0) without affecting its mRNA levels (Fig. 4, D and E). Collectively, these complementary observations demonstrate that anti-c-Fos UiPT bypasses the conventional requirement for substrate ubiquitination during proteasomal degradation.

**Fig. 4.**
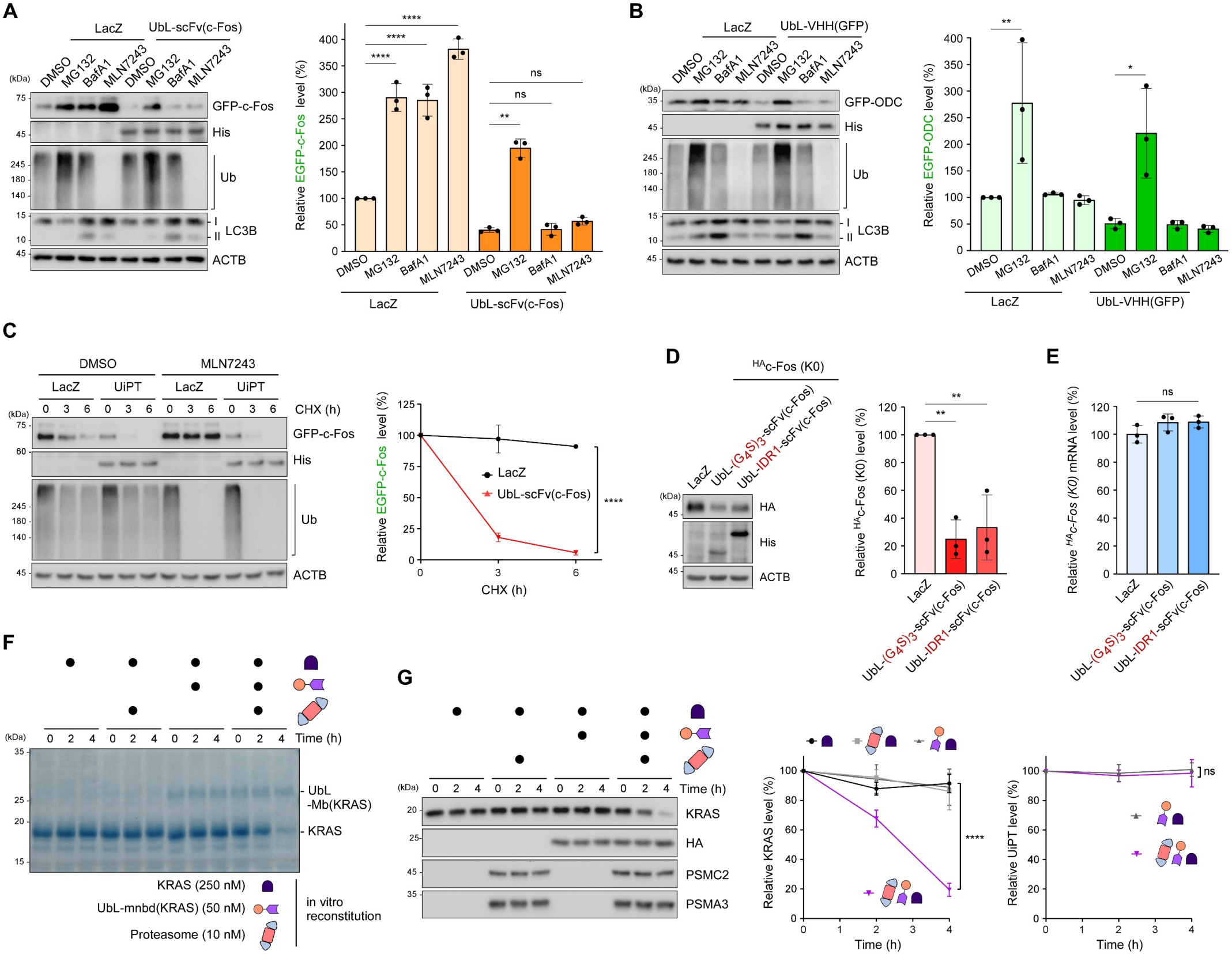
UiPT enables ubiquitin-independent TPD while remaining stable. (**A and B**) HEK293T cells co-expressing EGFP-c-Fos and UbL-scFv(c-Fos)^HB^ (A) or GFP-ODC and UbL-VHH(GFP)^HB^ (B) were incubated for 24 h, followed by DMSO, MG132 (10 μM), bafilomycin A1 (BafA1; 200 nM), or MLN7243 (1 μM) treatment for 6 h. Lysates were analyzed by immunoblotting (IB). Target levels were quantified relative to β-actin. (**C**) Cycloheximide (CHX) chase of EGFP-c-Fos co-expressed with UiPT or LacZ^V5^ in HEK293T cells following 24 h of transfection, with DMSO or MLN7243 treatment. EGFP-c-Fos levels were normalized to β-actin and to 0 h within each group. (**D**) A549 cells were co-transfected with lysine-less target substrate (^HA^c-Fos (K0)) and the indicated degrader constructs. ^HA^c-Fos (K0) levels were quantified relative to β-actin. (**E**) ^HA^c-Fos mRNA levels from (D) were quantified by qRT-PCR relative to GAPDH. (**F and G**) Bacterially expressed and purified KRAS (250 nM) and anti-KRAS UiPT (50 nM) were incubated with mammalian cell-derived 26S proteasomes (10 nM) in the indicated combinations. Samples collected at 0, 2, and 4 h were analyzed by Coomassie Brilliant Blue (CBB) staining (F) or IB (G). KRAS and degrader levels were quantified relative to their respective 0-h values. Data represent mean ± SD (*N* = 3). One-way ANOVA with Tukey’s post hoc test (A, B, D, E) or two-way ANOVA with Sidak’s post hoc test (C, G). ns, not significant; \**P* < 0.05, \*\**P* < 0.01, \*\*\**P* < 0.001, \*\*\*\**P* < 0.0001. *See* Supplementary Figure 4.

We next reconstituted anti-KRAS UiPT-mediated degradation using purified components to directly examine its biochemical mechanism. Bacterially expressed and purified KRAS and UbL-mnbd(KRAS) were incubated with mammalian cell-derived 26S proteasomes, and substrate turnover was monitored over time. KRAS remained stable in the absence of either UiPT or proteasomes, whereas the combination of both resulted in robust, time-dependent degradation, as assessed by Coomassie staining and immunoblotting (Fig. 4, F and G). This minimal reconstitution system demonstrates that UbL-mnbd(KRAS) and the 26S proteasome are sufficient to promote target degradation without additional ubiquitination machinery. Remarkably, anti-KRAS UiPT remained stable throughout the reaction while promoting efficient KRAS degradation at a substoichiometric ratio relative to the substrate (Fig. 4G). Thus, UbL-mnbd(KRAS) mediates Ub-independent proteasomal degradation while remaining stable during substrate turnover, preserving a key feature of endogenous proteasome shuttle factors.

### Broad substrate scope and proteome-wide selectivity of UiPT

Modular protein-based degraders offer a complementary strategy for targeting proteins that are difficult to address using conventional small-molecule approaches. To explore this potential, we expanded UiPT to target diverse disease-associated proteins and post-translationally modified protein species (Fig. 5A). We first targeted c-Myc and YAP, two oncogenic transcriptional regulators whose intrinsically disordered characteristics limit conventional ligand discovery (*64, 65*). c-Myc- and YAP-targeting UiPT constructs efficiently degraded cellular c-Myc and YAP levels, respectively (Fig. 5, B to E). We also investigated whether UiPT could selectively remove post-translationally modified proteins, for which modification-state-specific ligand development remains challenging (*66*). Phosphorylated IκB (p-IκB) targeting UiPT preferentially reduced the modified species while largely preserving total IκB abundance (Fig. 5F). The platform was further extended to tau, a key protein associated with neurodegenerative diseases, resulting in substantial target degradation (fig. S5A). In addition, a KRAS G12C-targeting UiPT selectively depleted mutant KRAS (Fig. 5, G and H), whereas UbL-mnbd(KRAS) targeted both wild-type and G12C-mutant KRAS (fig. S5C). Importantly, these reductions in target protein abundance occurred without corresponding changes in mRNA levels, supporting a post-translational degradation across diverse targets (Fig. 5, C, E, and H, and fig. S5B). These results illustrate the versatility of UiPT platform across diverse targets.

**Fig. 5.**
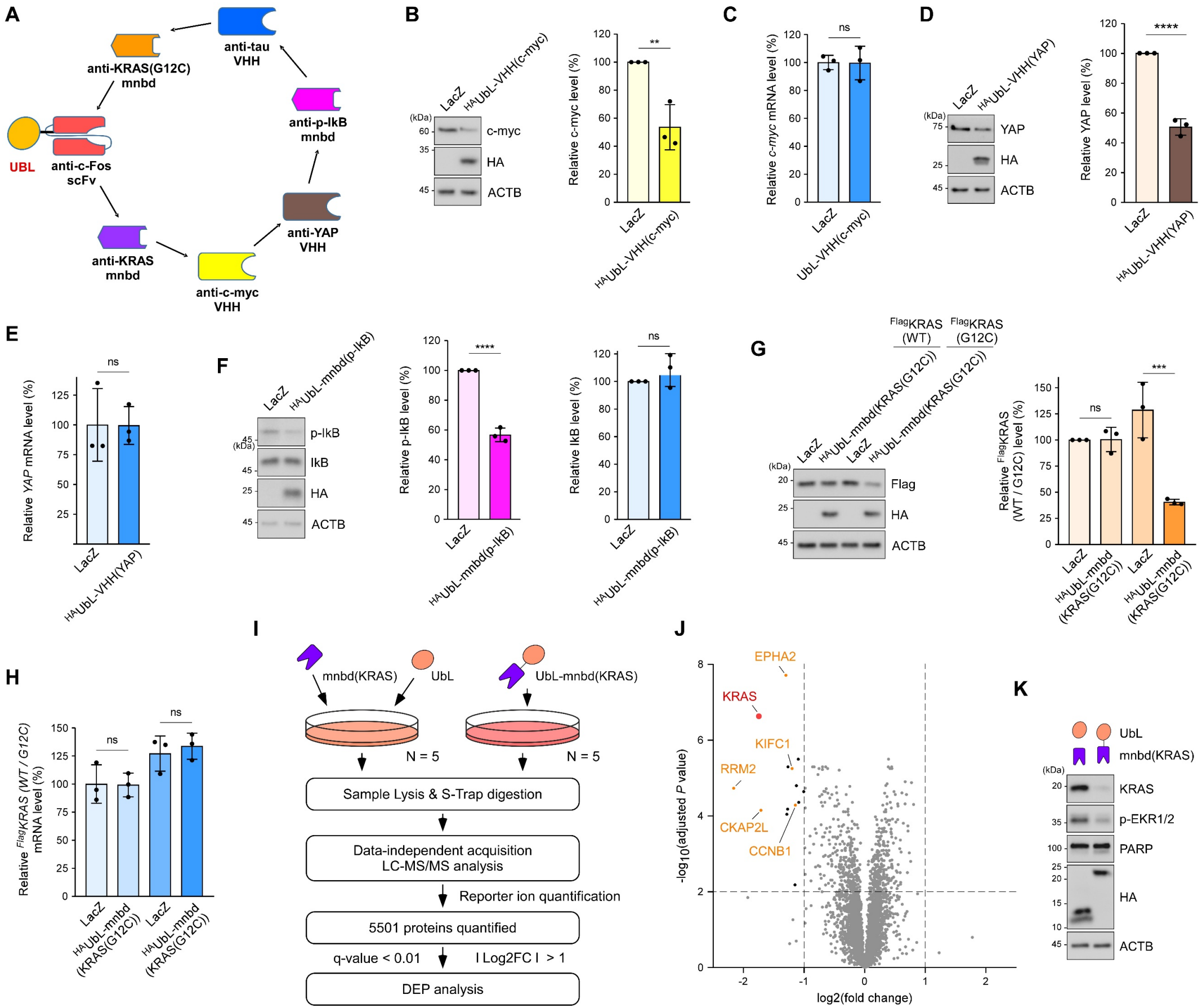
UiPT enables modular degradation of diverse targets and exhibits proteome-wide selectivity. (**A**) Schematic illustrating the modularity of UiPT through interchangeable target-binding domains, including scFvs, VHHs, and mnbds. (**B**) HEK293T cells were co-transfected with ^Flag^c-Myc and anti-c-myc UiPT or LacZ_V5_ for 24 h. WCLs were analyzed by immunoblotting (IB; left), and Flag-c-Myc levels were quantified (right). (**C**) ^Flag^c-Myc mRNA levels from (B) were measured by qRT-PCR. (**D and E**) HEK293T cells co-expressing ^Flag^YAP and anti-YAP UiPT or LacZ^V5^ for 24 h were analyzed by IB and densitometry (D) or qRT-PCR (E). (**F**) Endogenous phosphorylated IκB (p-IκB) and total IκB levels were examined by IB and densitometry following 24 h of anti-p-IkB UiPT expression in HEK293T cells. (**G and H**) HEK293T cells were co-transfected with ^Flag^KRAS WT or G12C and the indicated mutant KRAS-targeting UiPT or control constructs for 24 h. KRAS protein (G) and mRNA (H) levels were quantified. Protein levels were normalized to β-actin, and mRNA levels to GAPDH. For (B) to (H), *N* = 3, mean ± SD; ns, not significant, \*\**P* < 0.01, \*\*\**P* < 0.001, \*\*\*\**P* < 0.0001; two-tailed Student’s t-test or one-way ANOVA with Tukey’s post hoc test. (**I**) Schematic of Data-independent acquisition liquid chromatography–tandem mass spectrometry (DIA-LC-MS/MS) proteomic profiling comparing H358 cells expressing separate ^HA^UbL and ^HA^mnbd(KRAS) modules with fused UiPT (*N* = 5 per group). (**J**) Volcano plot of 5,501 quantified proteins. KRAS is highlighted in red, and KRAS downstream proteins in orange. (**K**) IB analysis of samples used for proteomic profiling. *See* Supplementary Figures 5.

To evaluate target specificity of UiPT, we performed quantitative data-independent acquisition mass spectrometry in H358 cells expressing UbL-mnbd(KRAS) or its separately expressed constituent modules (Fig. 5I). Principal component analysis revealed highly reproducible proteomic profiles across biological replicates (fig. S5D). Among the 5,501 quantified proteins, KRAS was significantly depleted following degrader expression (Fig. 5J). Notably, several proteins downstream of KRAS–ERK signaling, including RRM2, CCNB1, and KIFC1, were also downregulated, accompanied by reduced ERK1/2 phosphorylation (Fig. 5, J and K). Overall, proteomic profiling revealed that UiPT selectively depleted KRAS while producing minimal changes in the abundance of other quantified proteins.

### UiPT suppresses tumor growth and induces target degradation *in vivo* through distinct delivery modalities

To evaluate the activity of UiPT *in vivo*, we established H358 lung xenografts in nude mice. Tumor-bearing mice received weekly intratumoral injections of PBS or adeno-associated virus 2 (AAV2) encoding EGFP, UbL, mnbd(KRAS), or UbL-mnbd(KRAS). AAV2-mediated expression of UbL-mnbd(KRAS) significantly suppressed tumor growth compared with the control groups, including mice receiving the KRAS-binding monobody alone (Fig. 6, A and B). IB analysis of harvested tumor tissues revealed substantial KRAS depletion and reduced ERK1/2 phosphorylation in the UiPT-delivered group (Fig. 6, C and D). In contrast, KRAS mRNA levels remained unchanged, supporting post-translational target degradation *in vivo* (Fig. 6E). Body weights remained comparable across treatment groups throughout the experiment (Fig. 6F). Furthermore, serum biochemical analyses showed no significant differences in alanine aminotransferase (ALT), alkaline phosphatase (ALP), blood urea nitrogen (BUN), or uric acid (UA) levels at the experimental endpoint (Fig. 6G). These findings demonstrate that AAV2-mediated UiPT expression promotes KRAS depletion and suppresses tumor growth *in vivo* without detectable changes in the assessed systemic toxicity markers under the conditions tested (Fig. 6G). To further investigate the *in vivo* activity of UiPT using an alternative delivery strategy, we evaluated mRNA formulated in lipid nanoparticles (LNPs) in an A549 xenograft model. Mice treated with LNPs containing mRNA encoding UbL-IDR1-scFv(c-Fos) exhibited reduced tumor growth compared with the control groups (fig. S6, A and B). Analysis of tumor lysates showed that mRNA-LNP-mediated degrader expression decreased c-Fos abundance, and reduced cyclin D1 protein levels (fig. S6, C and D). At the transcriptional level, c-Fos expression remained unaffected, whereas cyclin D1 mRNA tended to decrease, suggesting attenuation of c-Fos-dependent transcriptional activity (fig. S6E). Body weights remained comparable across groups, and no significant differences were detected in the measured biochemical parameters of the serum at the experimental endpoint (fig. S6, F and G). Collectively, these findings demonstrate that UiPT can induce target degradation *in vivo* through both viral and non-viral delivery strategies while exerting anti-tumor activity, supporting its potential as a versatile therapeutic platform.

**Fig. 6.**
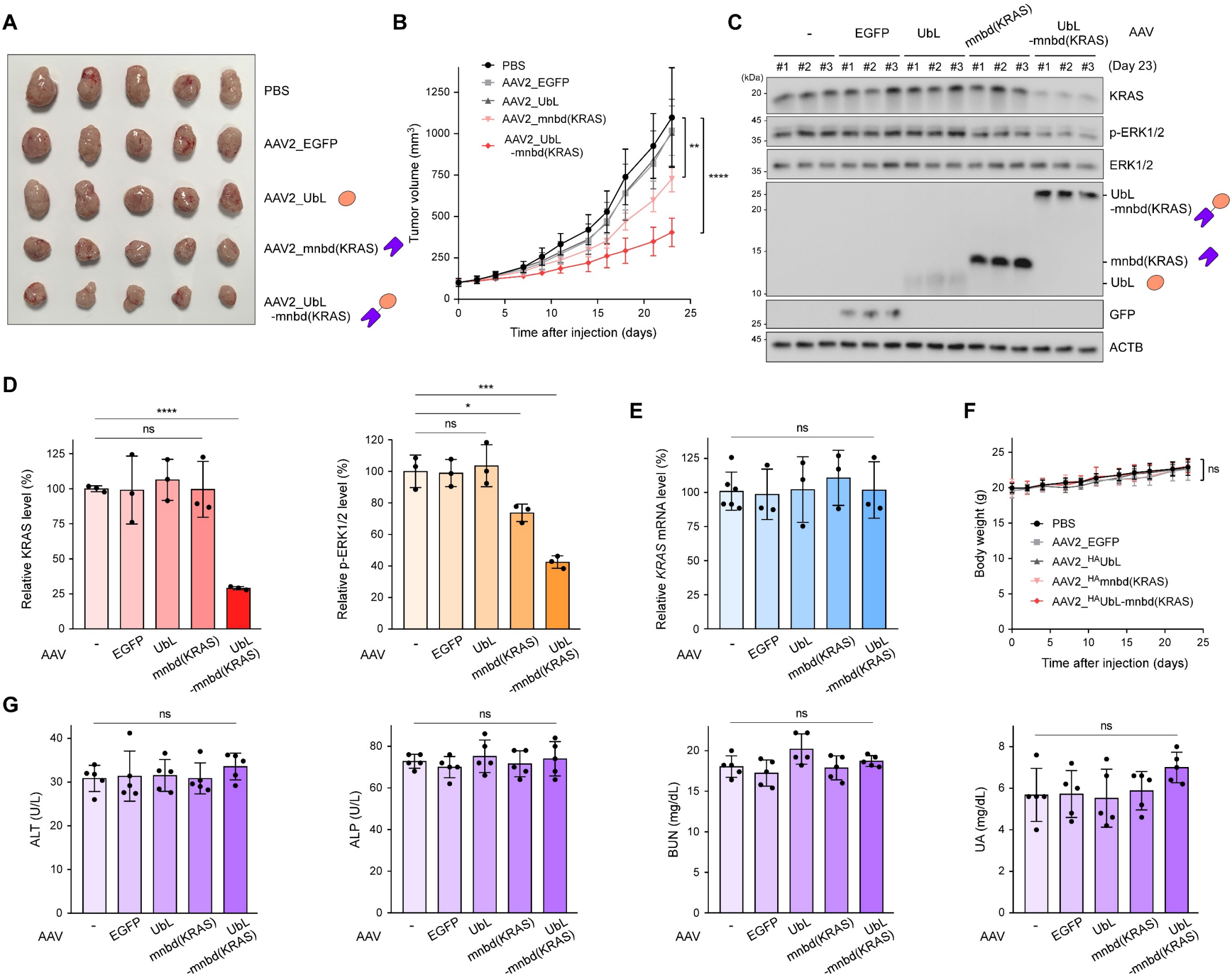
AAV2-mediated UiPT expression suppresses KRAS-driven tumor growth *in vivo*. (**A**) H358 xenograft-bearing nude mice were intratumorally injected with PBS or AAV2 encoding EGFP, ^HA^UbL, ^HA^mnbd(KRAS), or ^HA^UbL-mnbd(KRAS) (4 × 10⁹ vg per injection) once weekly. Representative images of tumors harvested on day 23 are shown. (**B**) Tumor volumes were measured at the indicated time points for 23 days. Data are mean ± SD, *N* = 5 per group, \*\**P* < 0.01, \*\*\*\**P* < 0.0001; two-way ANOVA with Sidak’s post hoc test. (**C**) Immunoblotting (IB) analysis of whole-tumor lysates using the indicated antibodies. (**D**) Quantification of KRAS (left) and phosphorylated ERK1/2 (p-ERK1/2; right) protein levels, both normalized to β-actin. *N* = 3, mean ± SD, \**P* < 0.05, \*\*\**P* < 0.001, \*\*\*\**P* < 0.0001, ns, not significant; one-way ANOVA with Tukey’s post hoc test. (**E**) KRAS mRNA levels in tumor tissues were determined by quantitative RT-PCR (qRT-PCR) and normalized to GAPDH. *N* = 3, mean ± SD, ns; one-way ANOVA with Tukey’s post hoc test. (**F**) Body-weight changes during the AAV2-delivery experiment. *N* = 5, mean ± SD, ns; two-way ANOVA with Sidak’s post hoc test. (**G**) Serum samples collected at the experimental endpoint were analyzed for alanine aminotransferase (ALT), alkaline phosphatase (ALP), blood urea nitrogen (BUN), and uric acid (UA) levels. *N* = 5, mean ± SD, ns; one-way ANOVA with Tukey’s post hoc test. *See* Supplementary Figure 6.

## Discussion

UiPT builds on earlier efforts to harness proteasomal proximity for targeted protein degradation while using a distinct substrate-delivery mechanism. Early studies demonstrated that artificial tethering to the proteasome can be sufficient to promote Ub-independent degradation, including an inducible system based on a RAD23-derived proteasome adaptor (*25, 27*). These studies established proteasomal recruitment as a viable basis for TPD and provided important precedents for the present work. Canonical proteasome shuttle factors presented an attractive starting point, with substrate recognition and proteasome engagement encoded by separable domains (*54*). The combination of selective cargo capture, proteasome delivery, and carrier stability provides a mode of action that is particularly well suited for targeted protein degradation. By replacing the Ub-binding function of a shuttle factor with a target-specific binding module while retaining its proteasome-interacting UBL domain, we generated UiPT to bridge selected substrates to the proteasome and thereby enable Ub-independent degradation. Together, these findings extend direct-to-proteasome TPD by recreating the native substrate-shuttling mechanism into a target-selective degradation strategy.

A key feature of the shuttle-factor mechanism is the stability of the carrier during substrate delivery (*60*). UiPT remained comparatively stable during target turnover in cells, while purified degrader remained intact during 26S proteasome-mediated substrate degradation *in vitro*. However, the long-term intracellular turnover of UiPT and its stability *in vivo* remain to be determined. More broadly, fusion of a UBL domain to a target-binding module may not, by itself, be sufficient to confer resistance to degradation, and the stability of individual UiPT constructs may also depend on the intrinsic properties of the binding module. In particular, degrader stability may vary according to whether the target-binding module contains an accessible degradation initiation region. Nevertheless, the principal UiPT constructs provide proof of concept for a stable degrader, reflecting a key characteristic of the shuttle factor-mimetic architecture.

A major advantage of UiPT is the breadth of targets that can be accessed through exchange of the target-binding module. Interchangeable scFv, VHH, and monobody modules enabled degradation of functionally and structurally diverse targets, including transcriptional regulators, signaling proteins, and disease-associated proteins. However, target binding and proteasome recruitment alone are unlikely to be sufficient for degradation of every protein. Efficient 26S proteasomal processing requires productive engagement of an accessible initiation region with the AAA+ ATPase machinery, and chemically induced recruitment of native proteins has previously been shown to result in degradation of only a subset of recruited targets (*40, 67*). Target topology, binder epitope, linker geometry, and the position at which the UBL domain engages the proteasome may therefore collectively influence UiPT efficiency. Defining these parameters should provide useful rules for extending the range of UiPT targets.

A protein-based degrader offers opportunities that complement existing small-molecule TPD strategies. Target recognition can be mediated by genetically encoded binders without requiring a ligand suitable for chemical conjugation, thereby facilitating the degradation of ligand-poor proteins as well as specific mutant and post-translationally modified states (*68*). Antibodies and engineered binding scaffolds generally provide highly selective target recognition, but off-target interactions and degradation may vary among individual UiPT constructs (*69*). Recent advances in de novo binder design are rapidly expanding the repertoire of compact and highly selective binding modules, which may further broaden the target space accessible to UiPT (*70*). These advantages, however, are accompanied by an important translational constraint. As a macromolecular degrader, UiPT requires intracellular expression or delivery. To address this limitation, we evaluated both viral and non-viral delivery approaches in vivo. AAV- and mRNA-LNP-mediated delivery each supported target depletion, together with suppression of downstream oncogenic signaling and tumor growth. The *in vivo* anti-cancer effect of UiPT, together with its stability in cellular and purified systems, supports its potential for therapeutic development. Nevertheless, challenges related to expression control, repeated administration, and potential immunogenicity remain to be addressed (*71*). Continued advances in gene delivery, mRNA therapeutics, and intracellular protein delivery will be important for improving the translational feasibility of protein-based degraders such as UiPT. By repurposing a native proteasome shuttle factor into a target-directed degrader, UiPT establishes a distinct and versatile approach to Ub-independent targeted protein degradation and expands the growing repertoire of proteasome-directed TPD strategies.

## Materials and Methods

### Study design

The study was designed to investigate the degradation activity, molecular mechanism, substrate selectivity, and therapeutic potential of UiPT using cellular assays, purified biochemical systems, quantitative proteomics, and mouse tumor models. Cell-based experiments were conducted to evaluate target degradation, degrader stability, and downstream biological effects, while *in vitro* reconstitution assays were used to examine proteasome-mediated substrate turnover under defined biochemical conditions. In vivo experiments assessed target depletion, tumor growth, body weight, and serum biochemical parameters. Sample sizes were chosen based on established practices in related biochemical and preclinical studies without formal power calculations. For animal experiments, mice were assigned to treatment groups after tumor establishment, with efforts to achieve comparable baseline tumor volumes. Investigators were not blinded during treatment administration, tumor measurements, or endpoint analyses. Samples were excluded only when technical issues, including unsuccessful tumor establishment, sample loss, or inadequate protein or RNA quality, prevented reliable analysis. All animal procedures were conducted in accordance with institutional animal care guidelines and protocols approved by the relevant Institutional Animal Care and Use Committees (IACUC). The principles of replacement, reduction, and refinement (3Rs) were followed by prioritizing non-animal experiments where feasible, limiting animal use to the numbers required for meaningful evaluation, and routinely monitoring animal welfare. Additional information on animal strains, sex, age, housing, tumor implantation, treatment regimens, and tissue collection is provided in the corresponding sections below.

### Antibodies and Reagents

The following primary antibodies were used: anti-c-Fos (Cell Signaling Technology [CST]), Streptavidin-HRP (MilliporeSigma, 1:1,000), anti-ACTB (MilliporeSigma, 1:3,000), anti-GFP (Santa Cruz Biotechnology [SCBT], 1:3,000), anti-RAD23A (CST, 1:3,000), anti-KRAS (abcam, 1:3,000), anti-HA (MilliporeSigma, 1:3,000), p-ERK1/2 (CST, 1:3,000), ERK1/2 (CST, 1:3,000), PARP (CST, 1:3,000), anti-cyclin D1 (CST, 1:2,000), anti-PSMC2 (SCBT, 1:1,000), anti-PSMA3 (Enzo Life Sciences, 1:1,000), anti-PSMD1 (SCBT, 1:1,000), anti-PSMB5 (Thermo Fisher Scientific [TFS], 1:1,000), anti-His (CST, 1:1,000), anti-LC3B (MilliporeSigma, 1:1,000), anti-Ub (SCBT, 1:3,000), anti-Flag (TFS, 1:1,000), anti-p-IkB (CST, 1:1,000), anti-IkB (CST, 1:2,000), anti-Tau (TFS, 1:2,000). HRP-conjugated secondary antibodies against mouse, rabbit, and rat IgG were obtained from Thermo Fisher Scientific (TFS) and used at a 1:10,000 dilution for immunoblotting (IB). MG132 was purchased from AG Scientific, whereas MLN7243 and bafilomycin A1 were obtained from Cayman Chemical. Cycloheximide (CHX) was purchased from MilliporeSigma, and puromycin was obtained from Cayman Chemical.

### SDS-PAGE and immunoblotting

Cultured cells were rinsed twice with phosphate-buffered saline (PBS) and lysed in RIPA buffer containing 50 mM Tris-HCl (pH 8.0), 150 mM NaCl, 1% NP-40, 0.5% sodium deoxycholate, and 0.1% SDS, supplemented with protease and phosphatase inhibitors. For tumor samples, excised tissues were homogenized in the same lysis buffer. Cell and tissue lysates were subsequently clarified by centrifugation at 13,000 rpm for 30 min at 4°C, and the resulting supernatants were collected for immunoblot analysis. Protein samples were combined with 5× SDS sample buffer to achieve final concentrations of 10% glycerol, 2% SDS, 0.05% bromophenol blue, 50 mM Tris-HCl (pH 6.8), and 5% 2-mercaptoethanol, followed by heating at 85°C for 15 min. Proteins were resolved by SDS-PAGE and transferred onto polyvinylidene difluoride (PVDF) membranes (0.45 μm pore size). Membranes were blocked with 2% bovine serum albumin (BSA) in Tris-buffered saline containing 0.1% Tween 20 (TBST; 20 mM Tris-HCl [pH 7.5] and 150 mM NaCl) and incubated with the indicated primary antibodies overnight. After three washes with TBST, membranes were probed with HRP-conjugated secondary antibodies for 2 h at room temperature. Immunoreactive bands were detected by chemiluminescence, and band intensities were quantified by densitometric analysis.

### Mammalian cell culture and transient transfection

A549 (Korean Cell Line Bank [KCLB], #10185), H358 (KCLB, #25807), and HCT116 (KCLB, #10247) cells, including derivatives stably expressing EGFP, scFv(c-Fos), or UbL-scFv(c-Fos), were maintained in RPMI 1640 medium (Wellgene). HEK293T cells were grown in DMEM (Wellgene). Both media were supplemented with 10% heat-inactivated fetal bovine serum (FBS; Gibco), 100 U/mL penicillin, 100 μg/mL streptomycin, and 2 mM L-glutamine. All cell cultures were maintained at 37°C in a humidified atmosphere containing 5% CO₂. For transient expression experiments, cells were seeded to reach approximately 70% confluence at the time of transfection. Plasmid DNA was introduced using Lipofectamine 3000 (TFS) according to the manufacturer’s instructions, with the total amount of DNA kept constant across conditions within each experiment. For protein turnover measurements, cells were treated with cycloheximide (CHX; 80 μg/mL) and harvested at the indicated time points.

### RNA isolation and quantitative RT-PCR (qRT-PCR)

Total RNA was isolated from cultured cells using TRIzol reagent (Favorgen) and further processed with RNeasy Mini Columns (Qiagen), including on-column DNase I digestion. Complementary DNA (cDNA) was generated using an RT-PCR premix (Bioneer). Quantitative RT-PCR (qRT-PCR) was subsequently performed with 20-fold diluted cDNA, SYBR qPCR Master Mix (Bioneer), and primers at a concentration of 10 µM. The target gene-specific primer sequences were as follows: for GAPDH, forward 5’-AGGGCCCTGACAACTCTTTT-3’ and reverse 5’-AGGGGTCTACATGGCAACTG-3’; for c-Fos, forward 5’-CACTCCAAGCGGAGACAGAC-3’ and reverse 5’-AGGTCATCAGGGATCTTGCAG-3’; for KRAS, forward 5’-GGACTGGGGAGGGCTTTCT-3’ and reverse 5’-GCCTGTTTTGTGTCTACTGTTCT-3’; for cyclin D1, forward 5’-GCTGCGAAGTGGAAACCATC-3’ and reverse 5’-CCTCCTTCTGCACACATTTGAA-3’; for c-Fos (K0), forward 5’-TACCCCTACGACGTGCCCG-3’ and reverse 5’-GAGTCTGCGGGTGAGTGGTAG-3’; for ^Flag^c-myc, forward 5’-GGCTCCTGGCAAAAGGTCA-3’ and reverse 5’-CTGCGTAGTTGTGCTGATGT-3’; for ^Flag^YAP, forward 5’-TGTCCCAGATGAACGTCACAGC-3’ and reverse 5’-TGGTGGCTGTTTCACTGGAGCA-3’; for ^Flag^KRAS (WT / G12C), forward 5’-GACTACAAAGACGATGACGACAAG-3’ and reverse 5’-CTTCCTGTAGGAATCCTCTATTGT-3’; for ^HA^tau, forward 5’-CCAAGTGTGGCTCATTAGGCA-3’ and reverse 5’-CCAATCTTCGACTGGACTCTGT-3’.

### Multiple sequence alignment and conservation analysis

The UBL domain sequences of RAD23A, UBQLN2, PRKN, and USP14 were aligned using ClustalW (https://www.genome.jp/tools-bin/clustalw). The resulting alignment was imported into GeneDoc in Clustal format (ALN), and selected sequences were manually adjusted within the alignment. Sequence conservation was visualized using the Conserved shading mode with four shading levels and thresholds of 100% (red), 80% (dark grey), and 60% (grey). The BLOSUM62 scoring matrix was used, and similarity groups were enabled. Amino acid residues within the groups DN, EQ, ST, KR, FYW, and LIVM were considered as similar for conservation-based shading. The amino acid sequences of the respective UBL domains were as follows: for RAD23A, MAVTITLKTLQQQTFKIRMEPDETVKVLKEKIEAEKGRDAFPVAGQKLIYAGKILSDDVPIRDYRIDEKNFVVVMVTKTKA; for UBQLN2, IKVTVKTPKEKEEFAVPENSSVQQFKEAISKRFKSQTDQLVLIFAGKILKDQDTLIQHGIHDGLTVHLVIKSQNR; for PRKN, MIVFVRFNSSHGFPVEVDSDTSIFQLKEVVAKRQGVPADQLRVIFAGKELRNDWTVQNCDLDQQSIVHIVQRPWRK; for USP14, YSVTVKWGKEKFEGVELNTDEPPMVFKAQLFALTGVQPARQKVMVKGGTLKDDDWGNIKIKNGMTLLMMGSADALPE.

### Cell proliferation assays

Cell proliferation was evaluated by direct cell counting and 5-ethynyl-2′-deoxyuridine (EdU) incorporation assays. For cell counting, H358 cells or the indicated HCT116 stable cell lines were seeded in 6-well plates at approximately 10% confluence and cultured for up to 96 h. At 24, 48, 72, and 96 h, cells were harvested using trypsin-EDTA and mixed with 0.4% trypan blue at a 1:1 volume ratio. A 20 μL aliquot of each suspension was loaded into a hemocytometer, and viable cells were counted microscopically. Cell counts were performed in triplicate for each condition. For EdU incorporation analysis, HCT116 stable cell lines expressing EGFP, scFv(c-Fos), or UbL-scFv(c-Fos) were plated onto glass coverslips in 12-well plates at comparable cell densities. Cells were incubated with EdU for 2 h to label newly synthesized DNA, followed by fixation and permeabilization. Incorporated EdU was detected using the Click-iT EdU imaging kit (TFS; C10269) according to the manufacturer’s instructions. Nuclei were counterstained with DAPI, and fluorescence images were acquired by microscopy. The proportion of EdU-positive cells was calculated relative to the total number of DAPI-stained nuclei.

### Colony formation assay

For colony formation assays, H358 cells or HCT116 stable cell lines expressing the indicated constructs were plated in 6-well plates at a density of 2 × 10³ cells per well. Following 9 days of culture, cells were fixed with methanol for 30 min and stained with 0.1% crystal violet (MilliporeSigma) for 15 min. Excess stain was removed by repeated washing with PBS, and the plates were allowed to air-dry before imaging. Colony-forming areas were quantified using ImageJ software.

### Flow cytometric analysis of target protein degradation and cell cycle distribution

To assess UiPT-mediated target degradation, HEK293T cells stably expressing EGFP-c-Fos were transfected with anti-c-Fos degrader constructs, with or without the RAD23A IDR1 region, linked to mCherry through a P2A self-cleaving peptide. In separate experiments, HEK293T cells were co-transfected with GFP-ODC and plasmids encoding UbL-VHH(GFP)-P2A-mCherry or the indicated control constructs. After 24 h, cells were collected, washed, and resuspended in FACS buffer consisting of PBS supplemented with 0.2% bovine serum albumin (BSA), 0.1% sodium azide, and 2 mM EDTA. GFP fluorescence was measured in mCherry-positive cells using a BD LSRFortessa X-20 flow cytometer, with FITC and PE channels used to detect GFP and mCherry, respectively. Flow cytometry data were processed using FlowJo software (version 10.9.0). For cell cycle profiling, HCT116 cells stably expressing EGFP, scFv(c-Fos), or UbL-scFv(c-Fos) were collected and fixed overnight in 70% ethanol. Following fixation, cells were washed and incubated with DAPI/Triton X-100 staining solution for 30 min at room temperature in the dark. DNA content was determined using a BD LSRFortessa flow cytometer with UV excitation (340–380 nm). FlowJo software was used to determine the proportions of cells in the G0/G1, S, and G2/M phases of the cell cycle.

### Flow cytometric analysis of apoptosis

Apoptosis was assessed in H358 cells expressing the indicated KRAS-targeting UiPT or control constructs using Annexin V-FITC and 7-aminoactinomycin D (7-AAD) staining. Cells were harvested, washed with PBS, and processed using the Annexin V-FITC Apoptosis Detection Kit (Thermo Fisher Scientific) according to the manufacturer’s instructions. Briefly, cells were incubated with Annexin V-FITC in the supplied binding buffer for 15 min at room temperature, followed by centrifugation at 400 × g for 5 min at 4°C. After washing with binding buffer, cells were stained with 7-AAD (BioLegend) and analyzed using a BD LSRFortessa X-20 flow cytometer. Annexin V-FITC and 7-AAD fluorescence signals were detected using the FITC and PerCP-Cy5.5 channels, respectively. Annexin V-positive/7-AAD-negative cells were classified as early apoptotic, whereas double-positive cells were classified as late apoptotic or secondary necrotic. The combined populations were used to determine the proportion of apoptotic cells.

### Generation of stable cell lines

Stable cell lines were established by retroviral transduction followed by antibiotic selection and single-cell cloning. HEK293T cells stably expressing EGFP-c-Fos and HCT116 cells expressing EGFP, scFv(c-Fos), or UbL-scFv(c-Fos) were generated using retroviral vectors encoding the corresponding constructs. Following transduction, cells were subjected to puromycin selection to enrich for successfully transduced populations. Individual cells were subsequently isolated and expanded to establish clonal cell lines. Expression of the introduced proteins was verified by IB, and clones exhibiting stable expression of the respective constructs were selected for subsequent experiments.

### Affinity purification, immunoprecipitation, and native PAGE analysis of proteasome complexes

For affinity purification of proteasome complexes and HA immunoprecipitation, cells were harvested in lysis buffer containing 25 mM Tris-HCl (pH 7.5), 10% glycerol, 5 mM MgCl₂, 1 mM ATP, 1 mM DTT, and protease inhibitor cocktails, followed by homogenization using a Dounce homogenizer. Cell lysates were incubated overnight at 4°C with streptavidin-conjugated agarose beads for purification of biotin-tagged proteasome complexes or with anti-HA magnetic beads for immunoprecipitation of HA-tagged proteins and their associated complexes. The beads were washed five times with buffer containing 20 mM Tris (pH 7.5), 15% glycerol, 1 mM EDTA, 150 mM KCl, 0.05% NP-40, 1 mM DTT, and 0.2 mM PMSF. For biotin-based affinity purification, bound complexes were eluted by incubation with TEV protease for 3 h at 30°C in buffer containing 50 mM Tris-HCl (pH 7.5), 1 mM ATP, and 10% glycerol. The recovered proteasome complexes were concentrated using Amicon Ultra-0.5 centrifugal filter units (MilliporeSigma). In contrast, HA-immunoprecipitated proteins were recovered by directly adding SDS sample buffer to the beads, followed by heating, and analyzed by immunoblotting (IB). For native PAGE analysis, purified proteasome complexes were prepared in Tris-Glycine Native Sample Buffer (Thermo Fisher Scientific [TFS]) and resolved on 3–8% NuPAGE Tris-Acetate gels (TFS) at 150 V for 4–5 h. Proteasomal activity was evaluated by incubating the gels in assay buffer containing 20 mM Tris, 1 mM ATP, 5 mM MgCl₂, and 100 μM suc-LLVY-AMC. Where indicated, 0.02% SDS was added to activate 20S proteasomes. Following fluorescence-based in-gel activity detection, proteins were transferred to PVDF membranes for subsequent IB analysis.

### NanoBiT-based assessment of UiPT-mediated ternary complex formation

UiPT-mediated proximity between target proteins and the 26S proteasome was evaluated using a NanoBiT-based protein complementation assay. HEK293T cells were co-transfected in 6-well plates with plasmids encoding SmBiT-tagged ADRM1 and either LgBiT-tagged KRAS or LgBiT-tagged c-Fos, together with the indicated degrader or control constructs, using Lipofectamine 3000 (Thermo Fisher Scientific [TFS]) according to the manufacturer’s instructions. At 18 h before luminescence measurements, transfected cells were replated into black-walled, clear-bottom 96-well plates. Following a total of 45 h after transfection, cells were treated with MG132 for an additional 3 h. For luminescence detection, culture medium was exchanged for 100 μL of fresh Opti-MEM per well, followed by the addition of 25 μL of 1× Nano-Glo Live Cell Luciferase Substrate (Promega). Plates were protected from light and incubated for 10 min at room temperature to stabilize the luminescent signal. Luminescence was then recorded at 1-min intervals over 10 min using a GloMax Discover Microplate Reader (Promega), with an integration time of 1,000 ms per well.

### Expression and purification of recombinant proteins

Recombinant His-tagged proteins were expressed in Escherichia coli BL21(DE3) cells transformed with the corresponding expression plasmids. Bacterial cultures were grown at 37°C until the optical density at 600 nm (OD_600_) reached approximately 0.5. Protein expression was induced with 0.5 mM isopropyl β-D-1-thiogalactopyranoside (IPTG), followed by incubation at 20°C for 16 h. Cells were harvested and resuspended in lysis buffer containing 50 mM Tris-HCl (pH 7.5), 250 mM NaCl, 5 mM MgCl₂, 5 mM imidazole, and 0.5 mM TCEP, supplemented with protease inhibitor cocktail, DNase I, and lysozyme. The bacterial suspensions were disrupted by sonication, and insoluble debris was removed by centrifugation. Clarified lysates were loaded onto a 5-mL HiTrap TALON crude column (Cytiva) pre-equilibrated with lysis buffer. The column was washed with 12 column volumes of wash buffer containing 50 mM Tris-HCl (pH 7.5), 250 mM NaCl, 5 mM MgCl₂, 10 mM imidazole, and 0.5 mM TCEP. Bound proteins were subsequently eluted using the same buffer composition supplemented with 300 mM imidazole. Protein-containing fractions were concentrated and buffer-exchanged into ATP-free reaction buffer containing 50 mM Tris-HCl (pH 7.5), 50 mM NaCl, 10 mM MgCl₂, 10% glycerol, and 0.5 mM TCEP using Amicon Ultra centrifugal filters (3 kDa molecular-weight cutoff).

### *In vitro* reconstitution of UiPT-mediated proteasomal degradation

To evaluate UiPT-mediated protein degradation in a cell-free system, recombinant KRAS4A (WT; 250 nM) and anti-KRAS UiPT (50 nM) were incubated with purified mammalian 26S proteasomes (10 nM) in the indicated combinations. The 26S proteasomes were affinity-purified from HEK293 cells stably expressing HTBH-tagged PSMD14 using the procedure described above. Reactions were performed in a total volume of 70 μL at 37°C for 4 h in buffer containing 50 mM Tris-HCl (pH 7.5), 50 mM NaCl, 10 mM MgCl₂, 10 mM ATP, 10% glycerol, and 0.5 mM TCEP. At 0, 2, and 4 h, 20-μL aliquots were withdrawn and mixed with 5× SDS sample buffer. Samples were heated at 85°C for 15 min to terminate the reactions, followed by SDS-PAGE and Coomassie brilliant blue (CBB) staining or immunoblotting (IB) to evaluate KRAS degradation and degrader stability. Protein band intensities were quantified by densitometric analysis.

### DIA-MS analysis

Protein samples were prepared from H358 cells after transfection with either separate HA-UbL and HA-mnbd(KRAS) constructs or the anti-KRAS degrader construct (HA-UbL-mnbd(KRAS)) in biological quintuplicates (N = 5 per group). Transfected cells were cultured at 37°C under 5% CO₂ until they reached nearly 100% confluence. Cells were washed three times with ice-cold PBS, snap-frozen in liquid nitrogen, lysed in freshly prepared MS lysis buffer containing 4% SDS and 0.1 M Tris-HCl (pH 8.0), heated at 95°C for 20 min, and sonicated. Lysates were cleared by centrifugation at 15,000 rpm for 20 min at room temperature (RT), and protein concentrations were determined using a BCA assay kit (TFS). An aliquot containing 40 μg of total protein per sample was precipitated in pre-chilled acetone at −20°C overnight and collected by centrifugation at 14,000 rpm for 10 min at 4°C. After air-drying, protein pellets were resuspended in denaturing buffer containing 5% SDS, 10 mM tris(2-carboxyethyl)phosphine, 50 mM chloroacetamide, and 50 mM HEPES (pH 8.5), heated at 95°C for 20 min, and acidified with phosphoric acid to pH ≤1. Following additional centrifugation, the samples were processed using S-Trap micro columns (Protifi), washed with 0.1 M HEPES in methanol, and digested on-column with trypsin at a 1:100 enzyme-to-protein ratio at 37°C for 18 h. Peptides were sequentially eluted with 40 μL each of 50 mM HEPES (pH 8.5), 0.2% formic acid in water, and 0.2% formic acid in 50% acetonitrile by centrifugation at 4,000 × g for 1 min. For peptide desalting, 10 μg of peptides from each sample was acidified using 10% trifluoroacetic acid and loaded onto an in-house-prepared StageTip containing a styrene–divinylbenzene reversed-phase sulfonate (SDB–RPS) disk in a 200-μL pipette tip. The StageTip was washed three times with 100 μL of 0.2% trifluoroacetic acid. Peptides were sequentially eluted with 40 μL of elution buffer 1 (0.2% trifluoroacetic acid in 60% acetonitrile) and 40 μL of elution buffer 2 (5% ammonium hydroxide in 80% acetonitrile). The two eluates were combined and dried under vacuum.

For LC–MS/MS analysis, each peptide sample was reconstituted in 10 μL of solvent A (0.1% formic acid and 2% acetonitrile in LC–MS-grade water) containing indexed retention-time (iRT) calibrant peptides at a final concentration of 120 fmol/μL, and 1 μL was injected onto a C18 trap column (75 μm I.D. × 1.5 cm) before separation on an EASY-Spray C18 analytical column (75 μm I.D. × 50 cm, 2 μm particle size; TFS) using an Ultimate 3000 RSLCnano system coupled to a Q Exactive HF-X mass spectrometer (TFS). Peptides were separated over a total runtime of 150 min using solvent B consisting of 0.1% formic acid in acetonitrile. Solvent B was increased from 5% to 8% over the first 5 min, from 8% to 25% between 5 and 107 min, and from 25% to 40% between 107 and 128 min at a flow rate of 300 nL/min. Solvent B was increased to 95% at 129 min, and the column was washed at 95% solvent B until 139 min at a flow rate of 350 nL min⁻¹. The column was returned to 5% solvent B at 140 min and re-equilibrated until the end of the 150-min run. Ionization was performed in positive-ion mode at a spray voltage of 2.0 kV, with the ion-transfer capillary maintained at 320°C.

Data were acquired in data-independent acquisition mode using Xcalibur software (TFS; ver. 4.6). Each acquisition cycle consisted of one full MS survey scan followed by 41 sequential DIA MS/MS scans. Full MS scans were acquired over a mass range of m/z 350–1,650 at a resolution of 120,000 FWHM at m/z 200, with an automatic gain control target of 3 × 10⁶ and a maximum injection time of 60 ms. The precursor mass range was analyzed using 41 sequential DIA isolation windows with an isolation width of 35 m/z. Precursor ions were fragmented by higher-energy collisional dissociation using stepped normalized collision energies of 25.5%, 27%, and 30%, with a default charge state of 3. DIA MS/MS spectra were acquired at a resolution of 30,000 FWHM at m/z 200, with an automatic gain control target of 3 × 10⁶, a maximum injection time of 55 ms, an MSX count of 1, and a fixed first mass of m/z 200.

Raw MS data were analyzed using Spectronaut ver. 21 (Biognosys AG, Schlieren, Switzerland), employing the library-free directDIA+ workflow. The DIA MS/MS spectra were searched against the UniProt human reference proteome downloaded on June 30, 2026 (20,431 human protein entries), supplemented with UiPT construct sequences, iRT calibrant peptide sequences, and common contaminant sequences. Trypsin/P specificity allowing up to two missed cleavages was applied. Carbamidomethylation of cysteine was specified as a fixed modification, whereas methionine oxidation and protein N-terminal acetylation were considered variable modifications. Peptide precursor and protein-group identifications were controlled at a 1% false discovery rate. Proteins represented by at least two peptides and quantified in at least four of five biological replicates in at least one of the two groups were retained for subsequent quantitative analysis.

Protein abundance data were processed in Perseus ver. 1.6.15.0. Protein-group intensities were log₂-transformed, and width-adjustment normalization was applied to equalize interquartile ranges across samples. Principal component analysis was conducted to visualize overall sample variation and assess separation between the control and experimental groups. Differential protein abundance was assessed using a two-sided Student’s t-test, and P values were adjusted for multiple testing using the Benjamini–Hochberg procedure. Differentially abundant proteins were defined as those with a Benjamini–Hochberg false discovery rate below 0.01 and a fold change of >2 or <0.5, corresponding to an absolute log₂ fold change greater than 1. The mass spectrometry proteomics data, including the raw and processed data, will be deposited in the ProteomeXchange Consortium via the PRIDE partner repository under the dataset identifier PXD084950.

### Animal models and tumor xenograft

All animal procedures were conducted in accordance with institutional guidelines for animal welfare and were approved by the Institutional Animal Care and Use Committees (IACUC) of Seoul National University (SNU-250819-2-1), the Catholic University of Korea (CUK-IACUC-2026-015), and SML Biopharm (SML-BP-IACUC-2025-11). Animals were maintained under specific pathogen-free conditions in institutional animal facilities. For the AAV2-mediated UiPT delivery experiments, 6-week-old male BALB/cAnN-Foxn1nu/Crl mice were obtained from Orient Bio (Gapyeong, Republic of Korea). H358-bearing mice were used to assess the antitumor activity and tolerability of intratumorally administered AAV2 encoding UiPT or the indicated control constructs. The corresponding tumor implantation procedures and AAV2 treatment conditions are described in the following section. For the mRNA-LNP delivery experiments, A549 xenografts were established in 6-week-old female BALB/cAnN-Foxn1nu/Crl mice purchased from Orient Bio (Seongnam, Republic of Korea). H358 (1 × 10^7^) or A549 cells (3 × 10^6^) were mixed with phosphate-buffered saline (PBS) and Matrigel (Corning) at a 1:1 ratio and injected subcutaneously into the right flank in a total volume of 100 μL using a 26-gauge needle. Tumor dimensions were measured using calipers, and tumor volumes were calculated as (length × width²)/2, where length and width represent the longest and shortest tumor diameters, respectively. Body weights were recorded every 2–3 days throughout the experiment.

### *In vivo* UiPT delivery using AAV

Once H358 xenograft tumors reached approximately 100 mm³, mice received intratumoral injections of PBS or AAV serotype 2 (AAV2) vectors encoding EGFP, ^HA^UbL, ^HA^ mnbd(KRAS), or ^HA^UbL-mnbd(KRAS) at a dose of 4 × 10⁹ viral genomes (vg) per injection in PBS, administered once weekly. All transgenes were expressed under the control of the 269-bp survivin core promoter to promote tumor-selective expression. Tumor growth and body weight were monitored three times per week throughout the treatment period. The experiment was terminated when tumors in the PBS-treated group reached approximately 1,000 mm³, at which point mice were euthanized and tumor tissues were harvested for subsequent biochemical analyses.

### Serum analysis

At the experimental endpoint, blood samples were collected and serum was isolated for subsequent analyses. Serum levels of alanine aminotransferase (ALT), aspartate aminotransferase (AST), alkaline phosphatase (ALP), uric acid (UA), creatinine (CREA), and blood urea nitrogen (BUN) were analyzed by KP&T (South Korea).

### mRNA synthesis and purification

The CUK3-1 mRNA expression platform, comprising a 5′ untranslated region (UTR), a 3′ UTR, and a poly(A) tail, was used for mRNA production. The complete platform sequence is described in Korean patent application KR10-2022-0115033. DNA sequences encoding EGFP, scFv(c-Fos), and anti-c-Fos UiPT constructs containing either a flexible GS linker or the RAD23A IDR1 region were individually cloned into the multiple cloning site of the expression vector. Plasmids were linearized with NotI (Enzynomics, Daejeon, Republic of Korea) before in vitro transcription (IVT). RNA synthesis was carried out at 37°C for 3 h using T7 RNA polymerase (Enzynomics), with N1-methylpseudouridine (TriLink BioTechnologies, San Diego, CA, USA) substituted for uridine to reduce innate immune activation. A Cap 1 structure was introduced co-transcriptionally using CleanCap (TriLink BioTechnologies) according to the manufacturer’s instructions. Following transcription, residual DNA templates were removed by treatment with DNase I (Enzynomics) at 37°C for 30 min. The resulting mRNA was subjected to lithium chloride precipitation and cellulose-based purification to reduce double-stranded RNA contaminants. RNA integrity was evaluated by electrophoresis on a 1% denaturing agarose gel, whereas RNA concentration and purity were assessed using a NanoDrop 2000 spectrophotometer (Thermo Fisher Scientific, Waltham, MA, USA).

### Formulation and characterization of mRNA-loaded lipid nanoparticles

Messenger RNA was encapsulated in lipid nanoparticles (LNPs) comprising ALC-0315, 1,2-distearoyl-sn-glycero-3-phosphocholine (DSPC), ALC-0159, and cholesterol (Avanti Polar Lipids, USA). The lipid components were dissolved in absolute ethanol and combined with mRNA prepared in 50 mM citrate buffer (pH 4.0), with the formulation adjusted to a nitrogen-to-phosphate (N/P) ratio of 6. Particle assembly was performed using a NanoAssemblr Ignite system (Precision NanoSystems, Canada) at a total flow rate of 10 mL/min and an organic-to-aqueous phase volume ratio of 1:3. Following assembly, the formulations underwent sequential dialysis against Tris buffer for 2 h at room temperature and then overnight at 4°C to exchange the solvent and stabilize the nanoparticles. The resulting mRNA-LNPs were concentrated at 4,000 × g using Amicon Ultra centrifugal filters with a 100-kDa molecular-weight cutoff (Merck Millipore, Germany), following the manufacturer’s instructions. Particle size was measured by dynamic light scattering (DLS) using a Zetasizer Nano ZS (Malvern Panalytical, Worcestershire, United Kingdom) after dilution in Tris buffer. Encapsulation efficiency was determined using the Quant-iT RiboGreen RNA Assay Kit (Thermo Fisher Scientific). Fluorescence measurements were obtained from untreated formulations to determine unencapsulated RNA and from Triton X-100-treated formulations to quantify total RNA after nanoparticle disruption. Encapsulation efficiency was calculated from the difference between total and unencapsulated RNA, expressed as a percentage of total RNA.

### *In vivo* UiPT delivery using mRNA-LNP

When A549 xenograft tumors reached approximately 50–100 mm³, mice were randomly assigned to treatment groups. Lipid nanoparticles encapsulating mRNA encoding EGFP, scFv(c-Fos), or anti-c-Fos UiPT constructs containing RAD23A IDR1 region were administered subcutaneously at a dose of 40 μg mRNA in 50 μL per injection. Control animals received an equivalent volume of Tris buffer. Injections were performed every 5 days for a total of four administrations, and tumor growth was assessed at 2- to 3-day intervals. Five days after the final dose, mice were euthanized by CO₂ asphyxiation. Blood samples were collected for serum biochemical analysis, and excised tumor tissues were processed for subsequent molecular and biochemical characterization.

### Densitometry and Statistical analysis

Immunoblot signals were quantified by densitometry using iBright Analysis Software (version 5.4.0). Statistical analyses were performed with GraphPad Prism (version 10.4.1). Depending on the experimental design, differences between groups were evaluated using unpaired Student’s t-tests, one-way analysis of variance (ANOVA), or two-way ANOVA, with Tukey’s or Sidak’s multiple-comparison tests applied where appropriate. Statistical significance was defined as P < 0.05. For DIA-MS-based proteomic analysis, protein-group abundances were quantified using Spectronaut (version 21) and subsequently analyzed in Perseus (version 1.6.15.0). Only proteins identified by at least two peptides and quantified in at least four of five biological replicates in at least one experimental group were included in the downstream analysis. Protein-group intensities were log₂-transformed and subjected to width-adjustment normalization to minimize differences in intensity distributions across samples. Principal component analysis (PCA) was performed to examine global proteomic variation and the separation between control and UiPT-treated samples. Differential protein abundance was evaluated using two-sided Student’s t-tests, followed by Benjamini–Hochberg correction for multiple comparisons. Proteins were considered differentially abundant when they met both criteria: an adjusted false discovery rate (FDR) < 0.01 and a fold change (FC) > 2 or < 0.5, equivalent to |log₂FC| > 1. The DIA-MS analysis included five biological replicates per group.

## Supporting information

Park et al_UiPT_Supplementary figures and legends

## Acknowledgments

Funding:

## Author contributions

Conceptualization: M.J.L. and S.H.P. Methodology: S.H.P., S.-Y.L., K.M.K., Y.J., E.K., D.H., J.-H.N., and M.J.L. Investigation: S.H.P., S.-Y.L., K.M.K., Y.J., E.K., D.H., J.-H.N., and M.J.L. Resources: M.J.L., J.-H.N., and D.H. Data curation: S.H.P., S.-Y.L., K.M.K., Y.J., E.K., D.H., J.-H.N., and M.J.L. Validation: S.H.P., S.-Y.L., K.M.K., Y.J., E.K., D.H., J.-H.N., and M.J.L. Formal analysis: S.H.P., S.-Y.L., K.M.K., Y.J., E.K., D.H., J.-H.N., and M.J.L. Visualization: S.H.P., S.-Y.L., K.M.K., Y.J., and E.K. Project administration: S.H.P., M.J.L., and J.-H.N. Supervision: M.J.L., J.-H.N., and D.H. Funding acquisition: M.J.L. and J.-H.N. Writing—original draft: S.H.P., M.J.L., E.K., S.-Y.L., and J.-H.N.

## Data, code, and materials availability

The raw DIA-LC-MS/MS proteomics data have been deposited at the ProteomeXchange Consortium via the PRIDE partner repository with the dataset identifier PXD084950. All other data needed to evaluate the conclusions in the paper are present in the paper and/or the Supplementary Materials. Plasmid constructs and stable cell lines generated in this study are available from M.J.L. upon reasonable request and subject to completion of an appropriate material transfer agreement. The anti-c-Fos scFv construct was obtained from Addgene (plasmid no. 182090). Other target-binding modules used in this study were generated based on amino acid sequences reported in the cited studies; the corresponding coding sequences were codon-optimized and synthesized by Twist Bioscience (*63, 72–76*). Commercially available reagents used in this study are listed in Materials and Methods. No custom code or software was generated in this study.

## Supplementary Materials

**This PDF file includes**

Figs. S1 to S6

## References

1. S. Wickner, M. R. Maurizi, S. Gottesman, Posttranslational quality control: folding, refolding, and degrading proteins. Science 286, 1888–1893 (1999).

2. W. E. Balch, R. I. Morimoto, A. Dillin, J. W. Kelly, Adapting proteostasis for disease intervention. Science 319, 916–919 (2008).

3. M. S. Hipp, P. Kasturi, F. U. Hartl, The proteostasis network and its decline in ageing. Nat Rev Mol Cell Biol 20, 421–435 (2019).

4. C. L. Klaips, G. G. Jayaraj, F. U. Hartl, Pathways of cellular proteostasis in aging and disease. J Cell Biol 217, 51–63 (2018).

5. A. Hershko, A. Ciechanover, The ubiquitin system. Annu Rev Biochem 67, 425–479 (1998).

6. C. M. Pickart, Mechanisms underlying ubiquitination. Annu Rev Biochem 70, 503–533 (2001).

7. O. Coux, K. Tanaka, A. L. Goldberg, Structure and functions of the 20S and 26S proteasomes. Annu Rev Biochem 65, 801–847 (1996).

8. A. H. de la Peña, E. A. Goodall, S. N. Gates, G. C. Lander, A. Martin, Substrate-engaged 26S proteasome structures reveal mechanisms for ATP-hydrolysis-driven translocation. Science 362, (2018).

9. Y. Dong, S. Zhang, Z. Wu, X. Li, W. L. Wang, Y. Zhu, S. Stoilova-McPhie, Y. Lu, D. Finley, Y. Mao, Cryo-EM structures and dynamics of substrate-engaged human 26S proteasome. Nature 565, 49–55 (2019).

10. M. Békés, D. R. Langley, C. M. Crews, PROTAC targeted protein degraders: the past is prologue. Nat Rev Drug Discov 21, 181–200 (2022).

11. P. M. Cromm, C. M. Crews, Targeted Protein Degradation: from Chemical Biology to Drug Discovery. Cell Chem Biol 24, 1181–1190 (2017).

12. M. Toure, C. M. Crews, Small-Molecule PROTACS: New Approaches to Protein Degradation. Angew Chem Int Ed Engl 55, 1966–1973 (2016).

13. D. P. Bondeson, C. M. Crews, Targeted Protein Degradation by Small Molecules. Annu Rev Pharmacol Toxicol 57, 107–123 (2017).

14. K. M. Sakamoto, K. B. Kim, A. Kumagai, F. Mercurio, C. M. Crews, R. J. Deshaies, Protacs: chimeric molecules that target proteins to the Skp1-Cullin-F box complex for ubiquitination and degradation. Proc Natl Acad Sci U S A 98, 8554–8559 (2001).

15. A. Domostegui, L. Nieto-Barrado, C. Perez-Lopez, C. Mayor-Ruiz, Chasing molecular glue degraders: screening approaches. Chem Soc Rev 51, 5498–5517 (2022).

16. P. Jevtić, D. L. Haakonsen, M. Rapé, An E3 ligase guide to the galaxy of small-molecule-induced protein degradation. Cell Chem Biol 28, 1000–1013 (2021).

17. T. Ishida, A. Ciulli, E3 Ligase Ligands for PROTACs: How They Were Found and How to Discover New Ones. SLAS Discov 26, 484–502 (2021).

18. L. Zhang, B. Riley-Gillis, P. Vijay, Y. Shen, Acquired Resistance to BET-PROTACs (Proteolysis-Targeting Chimeras) Caused by Genomic Alterations in Core Components of E3 Ligase Complexes. Mol Cancer Ther 18, 1302–1311 (2019).

19. P. Ottis, C. Palladino, P. Thienger, A. Britschgi, C. Heichinger, M. Berrera, A. Julien-Laferriere, F. Roudnicky, T. Kam-Thong, J. R. Bischoff, B. Martoglio, P. Pettazzoni, Cellular Resistance Mechanisms to Targeted Protein Degradation Converge Toward Impairment of the Engaged Ubiquitin Transfer Pathway. ACS Chem Biol 14, 2215–2223 (2019).

20. A. Hanzl, R. Casement, H. Imrichova, S. J. Hughes, E. Barone, A. Testa, S. Bauer, J. Wright, M. Brand, A. Ciulli, G. E. Winter, Functional E3 ligase hotspots and resistance mechanisms to small-molecule degraders. Nat Chem Biol 19, 323–333 (2023).

21. M. S. Gadd, A. Testa, X. Lucas, K. H. Chan, W. Chen, D. J. Lamont, M. Zengerle, A. Ciulli, Structural basis of PROTAC cooperative recognition for selective protein degradation. Nat Chem Biol 13, 514–521 (2017).

22. S. Khan, X. Zhang, D. Lv, Q. Zhang, Y. He, P. Zhang, X. Liu, D. Thummuri, Y. Yuan, J. S. Wiegand, J. Pei, W. Zhang, A. Sharma, C. R. McCurdy, V. M. Kuruvilla, N. Baran, A. A. Ferrando, Y. M. Kim, A. Rogojina, P. J. Houghton, G. Huang, R. Hromas, M. Konopleva, G. Zheng, D. Zhou, A selective BCL-X(L) PROTAC degrader achieves safe and potent antitumor activity. Nat Med 25, 1938–1947 (2019).

23. M. Zeng, Y. Xiong, N. Safaee, R. P. Nowak, K. A. Donovan, C. J. Yuan, B. Nabet, T. W. Gero, F. Feru, L. Li, S. Gondi, L. J. Ombelets, C. Quan, P. A. Jänne, M. Kostic, D. A. Scott, K. D. Westover, E. S. Fischer, N. S. Gray, Exploring Targeted Degradation Strategy for Oncogenic KRAS(G12C). Cell Chem Biol 27, 19–31.e16 (2020).

24. J. Kim, I. Byun, D. Y. Kim, H. Joh, H. J. Kim, M. J. Lee, Targeted protein degradation directly engaging lysosomes or proteasomes. Chem Soc Rev 53, 3253–3272 (2024).

25. D. M. Janse, B. Crosas, D. Finley, G. M. Church, Localization to the proteasome is sufficient for degradation. J Biol Chem 279, 21415–21420 (2004).

26. R. G. Joshi, S. Kulkarni, C. Ratna Prabha, Engineering degrons of yeast ornithine decarboxylase as vehicles for efficient targeted protein degradation. Biochim Biophys Acta 1850, 2452–2463 (2015).

27. S. R. Wilmington, A. Matouschek, An Inducible System for Rapid Degradation of Specific Cellular Proteins Using Proteasome Adaptors. PLoS One 11, e0152679 (2016).

28. X. Gu, C. Nardone, N. Kamitaki, A. Mao, S. J. Elledge, M. E. Greenberg, The midnolin-proteasome pathway catches proteins for ubiquitination-independent degradation. Science 381, eadh5021 (2023).

29. W. Huang, A. M. MacLean, A. Sugio, A. Maqbool, M. Busscher, S. T. Cho, S. Kamoun, C. H. Kuo, R. G. H. Immink, S. A. Hogenhout, Parasitic modulation of host development by ubiquitin-independent protein degradation. Cell 184, 5201–5214.e5212 (2021).

30. C. Nardone, J. Gao, H. S. Seo, J. Mintseris, L. Ort, M. C. J. Yip, M. Negasi, A. K. Besschetnova, N. Kamitaki, S. P. Gygi, S. Dhe-Paganon, N. C. Munshi, M. Fulciniti, M. E. Greenberg, S. Shao, S. J. Elledge, X. Gu, Structural basis for the midnolin-proteasome pathway and its role in suppressing myeloma. Mol Cell 85, 2597–2609.e2511 (2025).

31. C. Arkinson, K. C. Dong, C. L. Gee, S. M. Costello, A. C. Soe, G. L. Hura, S. Marqusee, A. Martin, NUB1 traps unfolded FAT10 for ubiquitin-independent degradation by the 26S proteasome. Nat Struct Mol Biol 32, 1752–1765 (2025).

32. Y. Shi, M. J. Long, M. M. Rosenberg, S. Li, A. Kobjack, P. Lessans, R. T. Coffey, L. Hedstrom, Boc(3)Arg-Linked Ligands Induce Degradation by Localizing Target Proteins to the 20S Proteasome. ACS Chem Biol 11, 3328–3337 (2016).

33. E. Miyamoto-Sato, S. Imanishi, L. Huang, S. Itakura, Y. Iwasaki, M. Ishizaka, A First-Class Degrader Candidate Targeting Both KRAS G12D and G12V Mediated by CANDDY Technology Independent of Ubiquitination. Molecules 28, (2023).

34. Y. Tu, Q. Yu, M. Li, L. Gao, J. Mao, J. Ma, X. Dong, J. Che, C. Zhang, L. Zeng, H. Zhu, J. Shao, J. Hou, L. Hu, B. Wan, J. Li, Y. Zhou, J. Zhang, DiPTAC: A degradation platform via directly targeting proteasome. Acta Pharm Sin B 15, 661–664 (2025).

35. J. Qu, X. Ren, F. Xue, Y. He, R. Zhang, Y. Zheng, H. Huang, W. Wang, J. Zhang, Specific Knockdown of α-Synuclein by Peptide-Directed Proteasome Degradation Rescued Its Associated Neurotoxicity. Cell Chem Biol 27, 751–762.e754 (2020).

36. C. Bashore, S. Prakash, M. C. Johnson, R. J. Conrad, I. A. Kekessie, S. J. Scales, N. Ishisoko, T. Kleinheinz, P. S. Liu, N. Popovych, A. T. Wecksler, L. Zhou, C. Tam, I. Zilberleyb, R. Srinivasan, R. A. Blake, A. Song, S. T. Staben, Y. Zhang, D. Arnott, W. J. Fairbrother, S. A. Foster, I. E. Wertz, C. Ciferri, E. C. Dueber, Targeted degradation via direct 26S proteasome recruitment. Nat Chem Biol 19, 55–63 (2023).

37. C. A. Loy, E. M. H. Ali, L. J. Seabrook, T. J. Harris, Jr., K. A. Kragness, L. Albrecht, D. J. Trader, ByeTAC: Bypassing E-Ligase-Targeting Chimeras for Direct Proteasome Degradation. J Med Chem 68, 9694–9705 (2025).

38. C. Song, Q. Liu, T. Wang, Y. Song, L. H. Sigua, P. M. Park, S. Ficarro, S. Lee, S. Picaud, P. Filippakopoulos, J. A. Marto, M. Kostic, A. D. Durbin, K. Anderson, J. Qi, Proteasome Cap Targeting Chimeras for Ubiquitination-Independent Targeted Protein Degradation. Angew Chem Int Ed Engl 65, e20039 (2026).

39. S. H. Park, Y. Jang, S. Y. Lee, E. Kim, D. Jeong, I. Byun, J. Kim, J. Yang, C. H. Lee, D. Han, J. H. Nam, M. J. Lee, Ubiquitin receptor-mediated, ubiquitin-independent targeted protein degradation via 26S proteasomes. Sci Adv 12, eaeh0227 (2026).

40. M. Balzarini, J. Tong, W. Gui, I. M. Jayalath, B. B. Schell, T. Kodadek, Recruitment to the Proteasome Is Necessary but Not Sufficient for Chemically Induced, Ubiquitin-Independent Degradation of Native Proteins. ACS Chem Biol 19, 2323–2335 (2024).

41. C. A. Loy, S. E. Vinogradsky, D. J. Trader, Two Mechanisms One Molecule: Developing a ‘Truly’ Bifunctional Degrader Targeting Rpn13 and CRBN. J Am Chem Soc 148, 30850–30860 (2026).

42. D. C. Butler, A. Messer, Bifunctional anti-huntingtin proteasome-directed intrabodies mediate efficient degradation of mutant huntingtin exon 1 protein fragments. PLoS One 6, e29199 (2011).

43. S. N. Joshi, D. C. Butler, A. Messer, Fusion to a highly charged proteasomal retargeting sequence increases soluble cytoplasmic expression and efficacy of diverse anti-synuclein intrabodies. MAbs 4, 686–693 (2012).

44. Y. Tamaki, A. Shodai, T. Morimura, R. Hikiami, S. Minamiyama, T. Ayaki, I. Tooyama, Y. Furukawa, R. Takahashi, M. Urushitani, Elimination of TDP-43 inclusions linked to amyotrophic lateral sclerosis by a misfolding-specific intrabody with dual proteolytic signals. Sci Rep 8, 6030 (2018).

45. G. Gallardo, C. H. Wong, S. M. Ricardez, C. N. Mann, K. H. Lin, C. E. G. Leyns, H. Jiang, D. M. Holtzman, Targeting tauopathy with engineered tau-degrading intrabodies. Mol Neurodegener 14, 38 (2019).

46. T. Furuhata, K. Yoshida, R. Fujita, J. Miyamoto, C. Moriyama, T. Masuda-Ozawa, H. Tsuchiya, Y. Saeki, A. Okamoto, Indirect ubiquitination independent of endogenous ubiquitination machinery for targeted protein degradation. Commun Chem 9, 52 (2026).

47. T. Sun, S. Zhai, B. König, I. Honin, C. E. Kponomaizoun, F. K. Hansen, Targeted Degradation of Histone Deacetylases via Bypassing E3 Ligase Targeting Chimeras (BYETACs). ACS Med Chem Lett 16, 1155–1162 (2025).

48. M. Casasampere, H. Carneros, T. Roda, A. Zuin, N. Gallisà-Suñé, A. González-Artero, B. Coll-Martínez, J. L. Abad, A. Alqahtani, J. Casas, P. Fernández-Nogueira, A. Delgado, J. Bujons, G. Fabriàs, B. Crosas, Expanding the targeted protein degradation approach with small molecule chimeras directed to the 26S proteasome. Nat Commun 17, (2026).

49. H. Wang, Y. Zheng, T. Wang, X. Zhang, P. Wang, C. Wei, H. Li, Q. Wang, L. Zhang, X. Ke, W. Xu, Structure-based engineering of the midnolin-proteasome pathway for targeted protein degradation. Protein Cell 17, 83–88 (2026).

50. J. Zhao, H. Wu, H. Yu, C. Li, Y. Mao, H. Yuan, S. Li, Targeted degradation of c-Myc through the midnolin-proteasome pathway. Proc Natl Acad Sci U S A 123, e2520128123 (2026).

51. L. Chen, K. Madura, Rad23 promotes the targeting of proteolytic substrates to the proteasome. Mol Cell Biol 22, 4902–4913 (2002).

52. M. F. Kleijnen, A. H. Shih, P. Zhou, S. Kumar, R. E. Soccio, N. L. Kedersha, G. Gill, P. M. Howley, The hPLIC proteins may provide a link between the ubiquitination machinery and the proteasome. Mol Cell 6, 409–419 (2000).

53. L. Chen, K. Madura, Evidence for distinct functions for human DNA repair factors hHR23A and hHR23B. FEBS Lett 580, 3401–3408 (2006).

54. T. D. Mueller, J. Feigon, Structural determinants for the binding of ubiquitin-like domains to the proteasome. Embo j 22, 4634–4645 (2003).

55. S. Elsasser, R. R. Gali, M. Schwickart, C. N. Larsen, D. S. Leggett, B. Müller, M. T. Feng, F. Tübing, G. A. Dittmar, D. Finley, Proteasome subunit Rpn1 binds ubiquitin-like protein domains. Nat Cell Biol 4, 725–730 (2002).

56. S. Elsasser, D. Chandler-Militello, B. Müller, J. Hanna, D. Finley, Rad23 and Rpn10 serve as alternative ubiquitin receptors for the proteasome. J Biol Chem 279, 26817–26822 (2004).

57. X. Chen, L. Randles, K. Shi, S. G. Tarasov, H. Aihara, K. J. Walters, Structures of Rpn1 T1:Rad23 and hRpn13:hPLIC2 Reveal Distinct Binding Mechanisms between Substrate Receptors and Shuttle Factors of the Proteasome. Structure 24, 1257–1270 (2016).

58. S. Heessen, M. G. Masucci, N. P. Dantuma, The UBA2 domain functions as an intrinsic stabilization signal that protects Rad23 from proteasomal degradation. Mol Cell 18, 225–235 (2005).

59. C. Heinen, K. Acs, D. Hoogstraten, N. P. Dantuma, C-terminal UBA domains protect ubiquitin receptors by preventing initiation of protein degradation. Nat Commun 2, 191 (2011).

60. S. Fishbain, S. Prakash, A. Herrig, S. Elsasser, A. Matouschek, Rad23 escapes degradation because it lacks a proteasome initiation region. Nat Commun 2, 192 (2011).

61. Q. Wang, A. M. Goh, P. M. Howley, K. J. Walters, Ubiquitin recognition by the DNA repair protein hHR23a. Biochemistry 42, 13529–13535 (2003).

62. S. Zhang, S. Zou, D. Yin, L. Zhao, D. Finley, Z. Wu, Y. Mao, USP14-regulated allostery of the human proteasome by time-resolved cryo-EM. Nature 605, 567–574 (2022).

63. R. Spencer-Smith, A. Koide, Y. Zhou, R. R. Eguchi, F. Sha, P. Gajwani, D. Santana, A. Gupta, M. Jacobs, E. Herrero-Garcia, J. Cobbert, H. Lavoie, M. Smith, T. Rajakulendran, E. Dowdell, M. N. Okur, I. Dementieva, F. Sicheri, M. Therrien, J. F. Hancock, M. Ikura, S. Koide, J. P. O’Bryan, Inhibition of RAS function through targeting an allosteric regulatory site. Nat Chem Biol 13, 62–68 (2017).

64. J. R. Whitfield, L. Soucek, MYC in cancer: from undruggable target to clinical trials. Nat Rev Drug Discov 24, 445–457 (2025).

65. A. Gridnev, S. Maity, J. R. Misra, Structure-based discovery of a novel small-molecule inhibitor of TEAD palmitoylation with anticancer activity. Front Oncol 12, 1021823 (2022).

66. A. J. Tao, G. E. Gadbois, S. A. Buczynski, F. M. Ferguson, Targeted protein degradation: Emerging concepts and protein state-specific targeting principles. Curr Opin Chem Biol 67, 102114 (2022).

67. T. Tomita, A. Matouschek, Substrate selection by the proteasome through initiation regions. Protein Sci 28, 1222–1232 (2019).

68. F. Shen, L. M. K. Dassama, Opportunities and challenges of protein-based targeted protein degradation. Chem Sci 14, 8433–8447 (2023).

69. F. Sha, G. Salzman, A. Gupta, S. Koide, Monobodies and other synthetic binding proteins for expanding protein science. Protein Sci 26, 910–924 (2017).

70. J. L. Watson, D. Juergens, N. R. Bennett, B. L. Trippe, J. Yim, H. E. Eisenach, W. Ahern, A. J. Borst, R. J. Ragotte, L. F. Milles, B. I. M. Wicky, N. Hanikel, S. J. Pellock, A. Courbet, W. Sheffler, J. Wang, P. Venkatesh, I. Sappington, S. V. Torres, A. Lauko, V. De Bortoli, E. Mathieu, S. Ovchinnikov, R. Barzilay, T. S. Jaakkola, F. DiMaio, M. Baek, D. Baker, De novo design of protein structure and function with RFdiffusion. Nature 620, 1089–1100 (2023).

71. L. Ou, M. T. Setegne, J. Elliot, F. Shen, L. M. K. Dassama, Protein-Based Degraders: From Chemical Biology Tools to Neo-Therapeutics. Chem Rev 125, 2120–2183 (2025).

72. T. N. Lupanova, A. V. Ulasov, Y. V. Khramtsov, A. A. Rozenkranz, G. P. Georgiev, A. S. Sobolev, Intracellular Delivery of an Antibody-Like Molecule Capable of Inhibiting c-Myc. Dokl Biochem Biophys 509, 70–72 (2023).

73. R. Zhou, H. Wang, G. M. Zhang, Y. Liu, X. L. Liu, Z. Li, G. Shi, J. Yuan, C. Qu, Y. Li, L. Chen, J. Huang, H. Zhou, L. Dai, C. Bai, J. Wang, L. Yu, Z. Li, Y. L. Li, Targeted degradation of endogenous YAP by nanobody bioPROTAC inhibits tumor progression. Nat Commun 16, 9374 (2025).

74. C. A. Olson, H. I. Liao, R. Sun, R. W. Roberts, mRNA display selection of a high-affinity, modification-specific phospho-IkappaBalpha-binding fibronectin. ACS Chem Biol 3, 480–485 (2008).

75. K. W. Teng, S. T. Tsai, T. Hattori, C. Fedele, A. Koide, C. Yang, X. Hou, Y. Zhang, B. G. Neel, J. P. O’Bryan, S. Koide, Selective and noncovalent targeting of RAS mutants for inhibition and degradation. Nat Commun 12, 2656 (2021).

76. C. Danis, E. Dupré, O. Zejneli, R. Caillierez, A. Arrial, S. Bégard, J. Mortelecque, S. Eddarkaoui, A. Loyens, F. X. Cantrelle, X. Hanoulle, J. C. Rain, M. Colin, L. Buée, I. Landrieu, Inhibition of Tau seeding by targeting Tau nucleation core within neurons with a single domain antibody fragment. Mol Ther 30, 1484–1499 (2022).

