## Supplementary material for "Shuttle Factor-Mediated Direct Proteasomal Targeting for a Ubiquitin-Independent Degrader Platform": Park et al_UiPT_Supplementary figures and legends


Seh Hoon Park *et al.*

*Corresponding author. Email: minjlee@snu.ac.kr


**This PDF file includes:**

Figs. S1 to S6

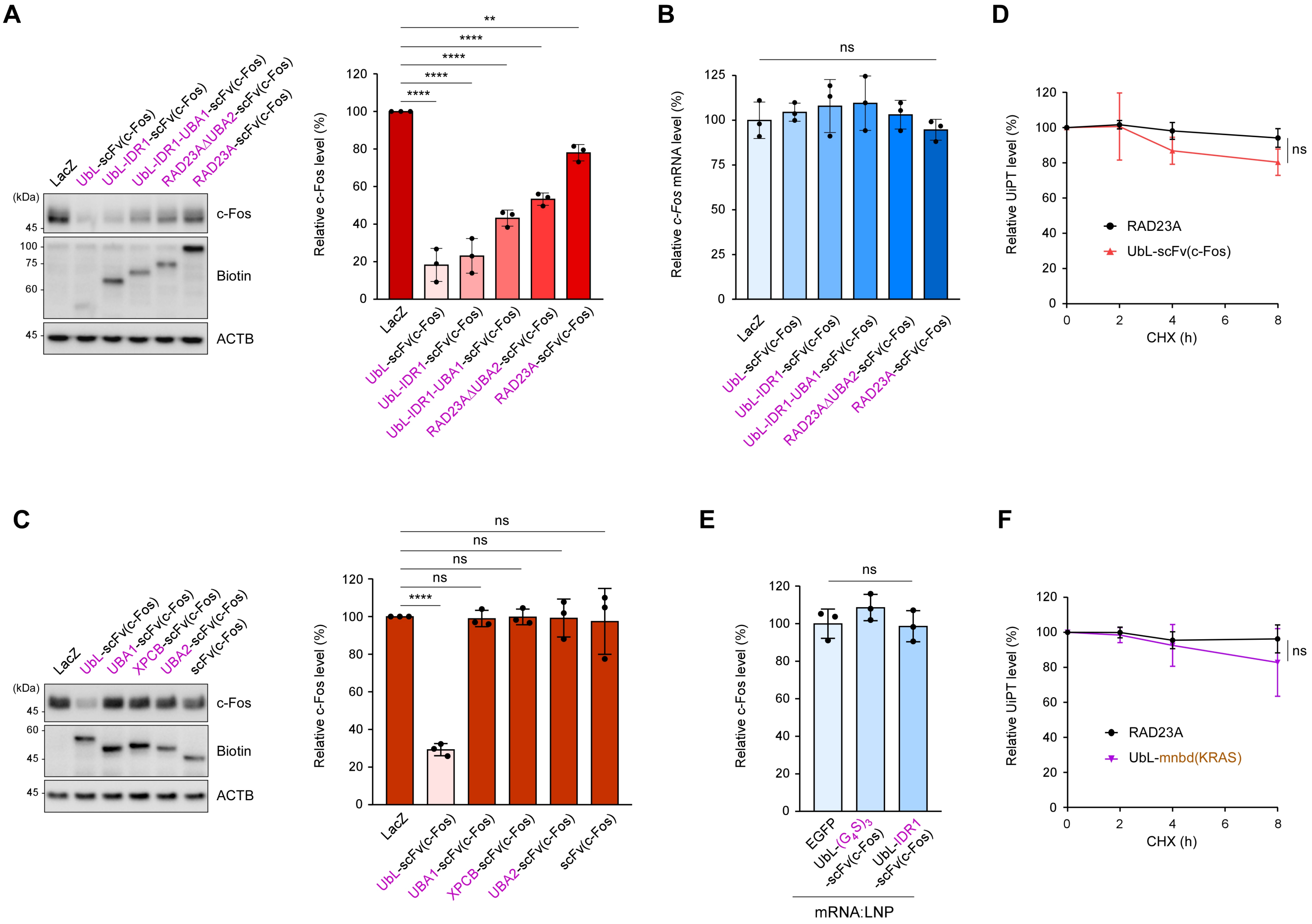


**Fig. S1. Domain optimization and additional characterization of UiPT-mediated target degradation. Related to Figure 1.**

**(A)** A549 cells were co-transfected with c-Fos and the indicated RAD23A truncation mutants fused to scFv(c-Fos). Whole-cell lysates (WCLs) were analyzed by immunoblotting (IB). Right, c-Fos quantification normalized to β-actin levels. $N = 3$, mean ± SD, $**P < 0.01$, $****P < 0.0001$; one-way ANOVA with Tukey’s post hoc test. (**B**) c-Fos mRNA levels from (A) were measured by quantitative RT-PCR (qRT-PCR) and normalized to GAPDH. $N = 3$, mean ± SD, ns, not significant; one-way ANOVA with Tukey’s post hoc test. (**C**) The RAD23A UBL domain was replaced with the indicated RAD23A domains fused to scFv(c-Fos) and evaluated for c-Fos degradation in A549 cells by IB. Bottom, c-Fos quantification normalized to β-actin levels. $N = 3$, mean ± SD, $****P < 0.0001$, ns; one-way ANOVA with Tukey’s post hoc test. (**D**) Quantification of RAD23A and indicated UiPT protein levels from the CHX chase experiment in Fig. 1F, normalized to β-actin levels and to the values at 0 h in each group. $N = 3$, mean ± SD, ns, not significant; two-way ANOVA with Sidak’s post hoc test. (**E**) c-Fos mRNA levels following co-transfection with the indicated mRNA constructs as in Fig. 1E were measured by qRT-PCR and normalized to GAPDH. $N = 3$, mean ± SD, ns; one-way ANOVA with Tukey’s post hoc test. (**F**) Quantification of RAD23A and indicated UiPT protein levels from the CHX chase experiment in Fig. 1I, normalized to β-actin levels and to the values at 0 h in each group. N = 3, mean ± SD, ns, not significant; two-way ANOVA with Sidak’s post hoc test.

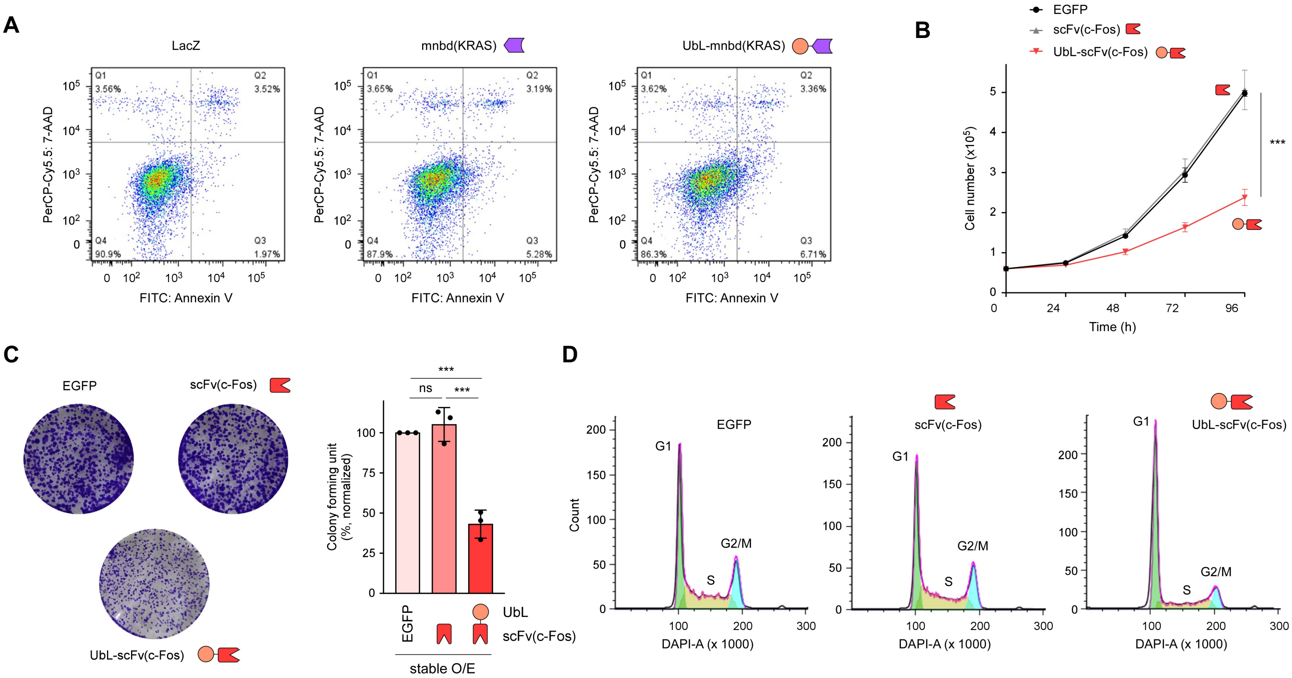



**Fig. S2. UiPT-mediated target degradation suppresses cancer cell proliferation and alters cell-cycle progression. Related to Figure 2.**

(**A**) Representative flow cytometry dot plots of H358 cells transfected with $LacZ^{V5}$, $^{HA}$mnbd(KRAS), or $^{HA}$UbL-mnbd(KRAS), stained with annexin V-FITC and 7-AAD to assess apoptosis. Quadrants indicate viable (lower left), early apoptotic (lower right), late apoptotic or membrane-compromised (upper right) and necrotic (upper left) cell populations. Quantification is shown in Fig. 2E. (**B**) Cell proliferation of HCT116 cells stably expressing EGFP, scFv(c-Fos)$^{HB}$, or UbL-scFv(c-Fos)$^{HB}$ was assessed by cell counting at the indicated time points over 96 h. $N = 3$, mean ± SD, $****P < 0.0001$; two-way ANOVA with Sidak’s post hoc test. (**C**) Colony formation assay of HCT116 stable cells described in (B). Representative images of crystal violet-stained colonies (left) and quantification normalized to EGFP controls (right). $N = 3$, mean ± SD, $***P < 0.001$, ns, not significant; one-way ANOVA with Tukey’s post hoc test. (**D**) Representative flow cytometry histograms of DAPI-stained HCT116 stable cells showing DNA-content distributions across G1, S, and G2/M phases. Cell-cycle quantification is shown in Fig. 2I.

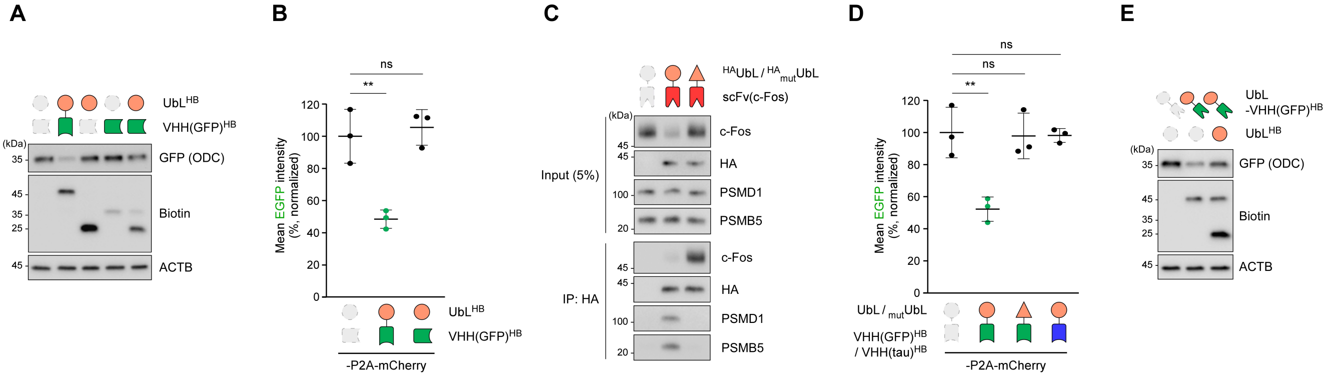


**Fig. S3. Additional mechanistic characterization of UiPT-mediated target recruitment and proteasomal degradation. Related to Figure 3.**

(**A**) HEK293T cells were co-transfected with GFP-ODC and the indicated individual or fused UbL and VHH(GFP) modules for 24 h. Whole-cell lysates (WCLs) were analyzed by immunoblotting (IB). (**B**) HEK293T cells were co-transfected with GFP-ODC and the indicated degrader constructs followed by P2A-mCherry for 24 h. GFP fluorescence in mCherry-positive cells was quantified by flow cytometry. $N = 3$, mean ± SD, $**P < 0.01$, ns, not significant; one-way ANOVA with Tukey’s post hoc test. (**C**) A549 cells were co-transfected with c-Fos and HA-tagged UbL-scFv(c-Fos) or its proteasome-binding-deficient mutant for 24 h. HA immunoprecipitates and input lysates were analyzed by IB for c-Fos, UiPT, and proteasome subunits. (**D**) GFP-ODC degradation was assessed by flow cytometry in HEK293T cells co-transfected with the indicated constructs followed by P2A-mCherry for 24 h. GFP fluorescence was quantified in mCherry-positive cells. $N = 3$, mean ± SD, $**P < 0.01$, ns; one-way ANOVA with Tukey’s post hoc test. (**E**) HEK293T cells were co-transfected with GFP-ODC and UbL-$VHH(GFP)^{HB}$ in the presence or absence of free $UbL^{HB}$ for 24 h to assess its competitive effect on UiPT-mediated degradation. WCLs were analyzed by IB.

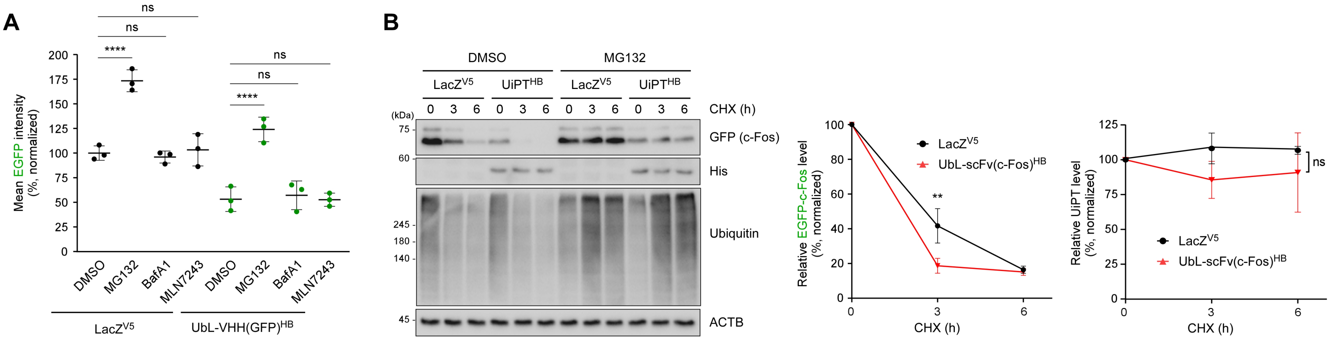


**Fig. S4. Additional validation of ubiquitin-independent, proteasome-dependent TPD activity of UiPT. Related to Figure 4.**

(**A**) HEK293T cells co-expressing GFP-ODC and UbL-VHH(GFP) were treated with DMSO, MG132 (10 μM), bafilomycin A1 (BafA1; 200 nM), or MLN7243 (1 μM) as in Fig. 4B. EGFP fluorescence in mCherry-positive cells was quantified by flow cytometry. $N = 3$, mean ± SD, $****P < 0.0001$, ns, not significant; one-way ANOVA with Tukey’s post hoc test. (**B**) HEK293T cells co-expressing EGFP-c-Fos and $UbL\text{-}scFv(c\text{-}Fos)^{HB}$ or $LacZ^{V5}$ were subjected to cycloheximide (CHX) chase following 24 h of transfection, in the presence of DMSO or MG132. Whole-cell lysates (WCLs) were analyzed by immunoblotting (IB). Left, representative IBs from three independent experiments; middle, EGFP-c-Fos quantification normalized to β-actin levels and to 0 h in each group. Right, quantification of EGFP-c-Fos in MG132-treated cells, normalized as in the middle panel. $N = 3$, mean ± SD, $**P < 0.01$, ns; two-way ANOVA with Sidak’s post hoc test.

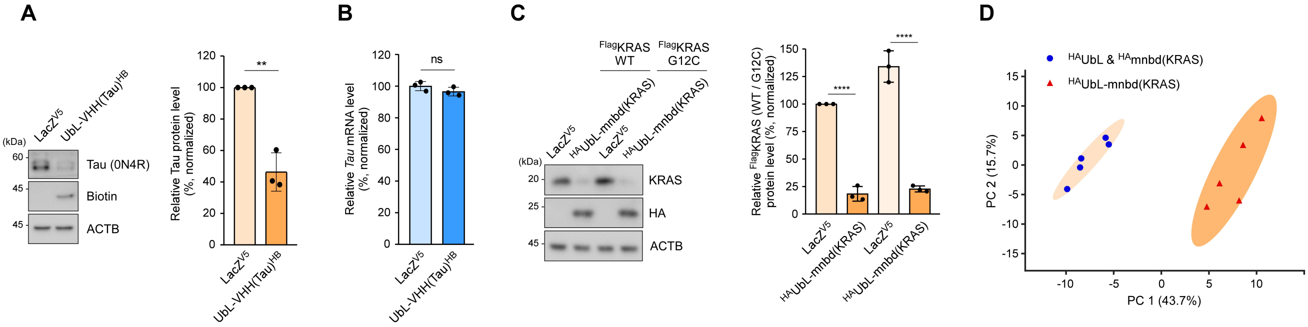



**Fig. S5. Additional characterization of UiPT modularity and proteome-wide selectivity. Related to Figure 5.**

(**A**) A549 cells were co-transfected with $^{HA}$tau (0N4R) and UbL-VHH(Tau)$^{HB}$ or LacZ$^{V5}$ for 24 h. WCLs were analyzed by IB (left), and tau protein levels were quantified (right), normalized to β-actin. $N = 3$, mean ± SD, $**P < 0.01$; two-tailed Student’s t-test. (**B**) Tau mRNA levels from (A) were determined by qRT-PCR and normalized to GAPDH. $N = 3$, mean ± SD, ns, not significant; two-tailed Student’s t-test. (**C**) HEK293T cells were co-transfected with KRAS WT or KRAS G12C and UbL-mnbd(KRAS) or LacZ$^{V5}$ for 24 h. WCLs were analyzed by IB (left), and KRAS protein levels were quantified (right), normalized to β-actin. $N = 3$, mean ± SD, $****P < 0.0001$; one-way ANOVA with Tukey’s post hoc test. (**D**) Principal component analysis (PCA) of DIA-LC-MS/MS proteomic profiles from H358 cells expressing separate $^{HA}$UbL and $^{HA}$mnbd(KRAS) modules or the fused $^{HA}$UbL-mnbd(KRAS) construct. Each point represents an independent biological replicate ($N = 5$ per group).

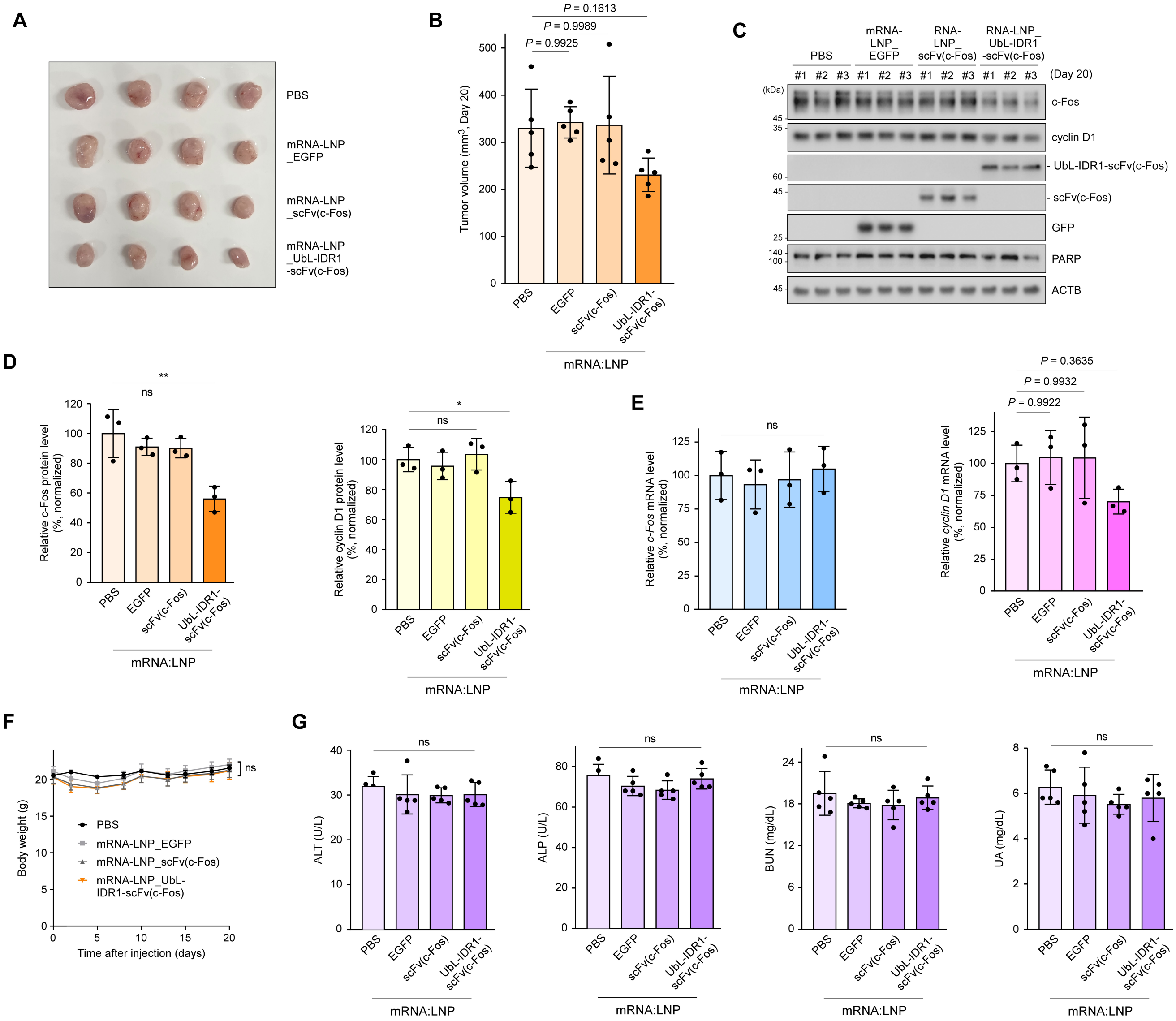



**Fig. S6. In vivo evaluation of mRNA-LNP-mediated UiPT delivery and antitumor efficacy. Related to Figure 6.**

(**A**) Representative images of A549 xenograft tumors harvested on day 20 from nude mice treated with PBS or lipid nanoparticles (LNPs) containing mRNA encoding EGFP, scFv(c-Fos)$^{HB}$, or UbL-IDR1-scFv(c-Fos)$^{HB}$. (**B**) Tumor volumes at the experimental endpoint (day 20). Data are mean ± SD, $N = 4$ per group; $P$ values are indicated; one-way ANOVA with Tukey’s post hoc test. (**C**) Immunoblotting (IB) analysis of whole-tumor lysates using the indicated antibodies. (**D**) Quantification of c-Fos (left) and cyclin D1 (right) protein levels, normalized to β-actin. $N = 3$, mean ± SD, $*P < 0.05$, $**P < 0.01$, ns, not significant; one-way ANOVA with Tukey’s post hoc test. (**E**) c-Fos (left) and cyclin D1 (right) mRNA levels in tumor tissues were determined by quantitative RT-PCR (qRT-PCR) and normalized to GAPDH. $N = 3$, mean ± SD, ns; $P$ values are indicated; one-way ANOVA with Tukey’s post hoc test. (**F**) Body-weight changes during the mRNA-LNP-delivery experiment. $N = 4$ per group, mean ± SD, ns; two-way ANOVA with Sidak’s post hoc test. (**G**) Serum samples collected at the experimental endpoint were analyzed for alanine aminotransferase (ALT), alkaline phosphatase (ALP), blood urea nitrogen (BUN), and uric acid (UA) levels. Data are mean ± SD, $N = 4$ per group, ns, not significant; one-way ANOVA with Tukey’s post hoc test.
